# Specific lipid changes control virion shape during influenza A virus infection

**DOI:** 10.64898/2026.12.22.776083

**Authors:** Antonio Santos-Peral, Balindile B. Motsa, Callie J. Donahue, Nathan T. Brandes, Edward A. Partlow, Nick Berg, Tongyu Liu, Benjamin Schwarz, Tijana Ivanovic

## Abstract

Influenza A virus (IAV) forms filamentous and spherical virions, whose shape influences viral persistence. Yet the mechanisms regulating shape remain unknown. Here, we identify specific lipids incorporated into virion membranes as shape determinants. Combining broad-targeted, acyl-chain-resolved lipidomics with flow virometry, we identified a lipidomic signature of shape shared across viral genetic backgrounds and producer cell types. Sphingomyelins were enriched in filamentous virions and ceramides, phosphatidylglycerol, and lysophospholipids in spherical virions. Virion lipid composition shifted toward the filament-associated signature as filamentation increased during infection. Cellular lipid remodeling largely mirrored changes in virion composition, suggesting a contribution of the cellular lipid environment to shape determination. Indeed, lipid supplementation or perturbation of host sphingolipid metabolism altered virion morphology in line with the lipidomic signature. Altogether, our findings establish virion lipid composition as both a determinant of virion shape and a source of phenotypic heterogeneity with potential consequences for virion function and host interactions.

## Introduction

Influenza A viruses (IAVs) display marked structural heterogeneity, ranging from spherical particles approximately 100 nm in diameter to filaments several microns long (1). This heterogeneity extends to virion protein composition, as particles differ in the abundance and spatial distribution of the major viral glycoproteins, hemagglutinin (HA) and neuraminidase (NA) (2, 3). Variation in virion physical properties, termed pleomorphism, is relevant to viral persistence. Spherical particles are more resource-efficient to produce (4), whereas filamentous virions better resist antibody neutralization and changes in humidity and pH, penetrate mucus more efficiently, and overcome entry barriers such as limited receptor availability (1, 5, 6). However, the mechanisms generating alternative shapes remain poorly understood.

Virion structural heterogeneity is established during assembly at the plasma membrane (PM). The matrix protein 1 (M1) oligomerizes and interacts with both the membrane lipids and the cytoplasmic tails of HA, NA, and matrix protein 2 (M2) (7–9). M1 forms an internal scaffold supporting the nascent virion (10) and has therefore long been considered a major virion-shape determinant (1). This view is supported by the greater structural order of M1 oligomers in filamentous than in spherical virions (11) and by amino-acid substitutions in M1 that alter virion shape (12, 13). Furthermore, exchanging the M1 gene between strains yields reciprocal changes in shape (14). However, accumulating evidence contradicts the view that M1 alone dictates virion morphology. Viruses with the same M1 variant can differ in morphology (14), and a given strain can produce filamentous or spherical virions in different cell types (15, 16). The XUd strain (X31 HA in an A/Udorn/307/72 backbone) produces a high proportion of filaments in MDCK cells but predominantly spherical particles in Calu-3 cells (17). Additionally, virion shape distributions change during infection and with infection context (17). For example, infections with XUd produce predominantly spherical particles early in infection and more filamentous progeny later, and the classically spherical PR8 (A/Puerto Rico/8/34) produces a greater proportion of filaments in low-MOI infections (17). Therefore, IAV virion shape is dynamic and not determined solely by genetics. It follows that infection context, time, and mutations, including those in M1, might instead affect the regulation of assembly. Nevertheless, the molecular factors regulating virion shape at the PM remain unknown but must include components whose abundance, organization, or activity can vary during infection.

The envelope lipids are a major structural component of virions whose role in assembly and shape determination have been largely overlooked. The budding of filamentous and spherical particles requires distinct membrane deformations, with filaments remaining flat in one dimension and spheres curving in all directions (18). The geometry of a biological membrane is governed by the interplay between proteins and lipids. Spontaneous membrane curvature arises from asymmetries within the bilayer, including differences between the inner and outer leaflet surface areas, and in the molecular geometry of constituent lipids. Lipid molecular shape influences a monolayer’s preferred curvature. Cylindrical lipids tend to favor flat monolayers, while conical lipids favor curved monolayers (19, 20). Proteins can deform a membrane away from its preferred curvature by exerting pulling or bending forces, scaffolding the membrane, or introducing asymmetries through insertion or wedging (18, 21). Lipid composition also influences the membrane bending elasticity, which determines the resistance of the bilayer to deformation (18). Despite the important contribution of lipids to membrane shaping, little is known about their contribution to IAV assembly and virion shape determination.

The lipid composition of IAV envelopes resembles that of lipid rafts (22–25). Lipid rafts are tightly packed, sterol- and sphingolipid-enriched PM microdomains with liquid-ordered (Lo) properties (26). The Lo phases spatially segregate from liquid-disordered (Ld) phases and confer to membranes higher bending resistance (27). Viral HA and NA localize to lipid rafts (22, 23, 25, 28), which have been proposed to coalesce, cluster viral proteins, and support virion budding (25, 29). Raft-associated budding has also been reported for retroviruses (30), paramyxoviruses (31), and filoviruses (32). Lipidomic analyses of IAV envelopes supported their resemblance to raft domains (24, 33–36) and revealed similarities to the HIV envelope (37–39). Together, these studies established a model of IAV assembly at lipid rafts, framing the viral envelope simply as a raft-like membrane.

Nevertheless, evidence points to greater variability and complexity in viral envelopes. Variation in virion lipid composition has been demonstrated across producer cell systems for HIV-1 and other retroviruses (38, 40), and between IAVs produced in two MDCK-cell clones (34). Moreover, evidence challenges a strictly raft-only model of IAV membrane organization. This includes lipid compositional differences between detergent-soluble and detergent-insoluble viral envelope fractions (22), exclusion of M2 from lipid rafts and its localization at Lo-Ld phase boundaries during virion scission (25, 41), and magic-angle-spinning nuclear magnetic resonance spectroscopy showing coexistence of Lo and Ld phases in virions (42). Altogether, these findings suggest that the raft-like model oversimplifies IAV membrane organization.

We asked whether IAV virions of different morphologies have distinct lipid compositions and whether these differences contribute to shape determination. We combined flow virometry to quantify virion shape with large-scale lipidomic profiling of shape-enriched virions, virions from different infection stages, and of matched producer cells. We centered our analysis on four strains: PR8, XUd, and their M1 gene-swap viruses (PR8(Ud-M1) and XUd(PR8-M1)). This design allowed us to assess lipid-shape associations while distinguishing from shape-independent effects of the viral genetic backbone and M1 gene on virion lipid composition. We found that the virion lipidome is a variable phenotype influenced by viral genetic backbone, producer cell type, time post-infection, and virion morphology. We identified a lipidomic signature associated with virion shape, linked these compositional differences to remodeling of the cellular lipid environment, and confirmed a mechanistic role for sphingolipids, lysolipids and anionic lipids in viral assembly and shape determination.

## Results

### Virion lipid composition varies with viral strain and particle shape

To investigate whether lipid composition differs between virions of different morphologies, we performed lipidomic profiling of IAV envelopes from PR8, XUd, PR8(Ud-M1), and XUd(PR8-M1) strains produced in A549 and MDCK-SIAT1 (hereafter, MDCK) cells during the late stages (20–32 hours post-infection [hpi]) of single-cycle, high-MOI (6 IU/cell) infections. To limit confounding effects from infection time and to maximize shape differences across strains (17), we discarded viruses produced during the first 20 h of infection. As expected for these conditions, flow virometry revealed only about 10% filamentous progeny for PR8 and approximately 50% filamentous progeny for XUd (Fig. 1A-B, S1 and S2A). The M1-swapped viruses displayed intermediate phenotypes. Samples were then shape-enriched by low-speed centrifugation (Fig. 1A) (5), which preferentially retained spheres in the supernatant and filaments in the pellet (Fig. 1B; S1 and S2A), before broad targeted mass spectrometry (MS)-based lipidomics.

**Figure 1.**
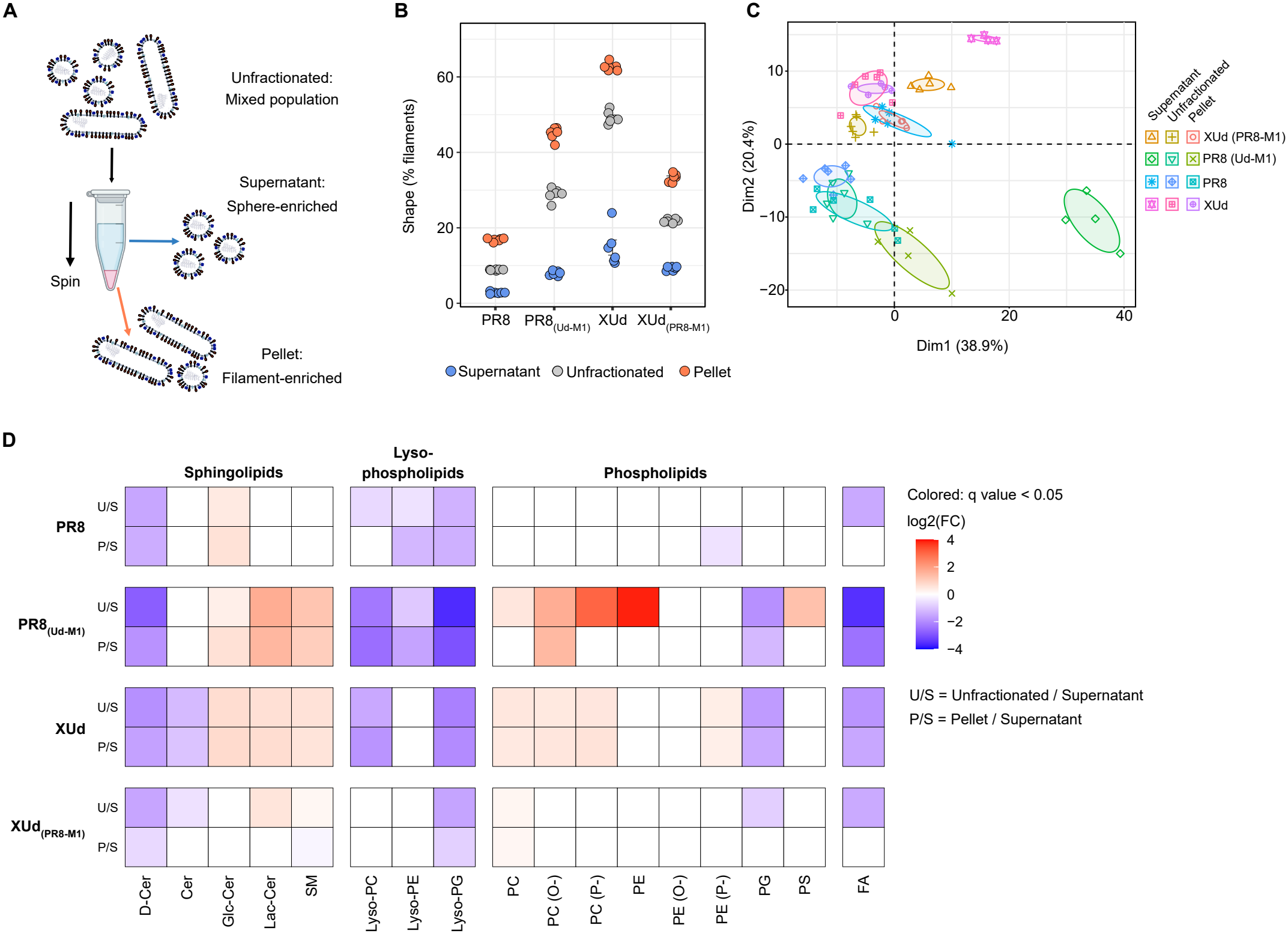
Virion lipid composition varies within IAV populations according to virion shape. A) Schematic of the low-speed centrifugation approach used to generate shape-enriched virus fractions. B) Percentage of filamentous virions measured by flow virometry in the unfractionated sample (grey) and the corresponding sphere-enriched supernatant (blue) and filament-enriched pellet (orange) fractions for PR8, XUd, XUd(PR8-M1), and PR8(Ud-M1) produced in MDCK cells. C) PCA of 362 individual virion lipid species across strains. D) Heatmap comparing lipid class abundance between the unfractionated and supernatant (U/S) and pellet and supernatant (P/S) samples for each virus strain. Values are log2 fold changes (FC). Colored cells indicate significant differences after false discovery rate (FDR) correction (q < 0.05). Six replicate samples were generated per strain–fraction combination. Samples excluded before lipidomic analysis (Methods) were: XUd pellet (n = 1), XUd supernatant (n = 2), PR8(Ud-M1) pellet (n = 2), PR8(Ud-M1) supernatant (n = 2), PR8 supernatant (n = 1), XUd(PR8-M1) pellet (n = 1), and XUd(PR8-M1) supernatant (n = 1). In E), independent unpaired Welch’s t-tests were performed. FDR correction was applied separately within each virus dataset.

Our lipidomics approach prioritized resolving both lipid headgroup identity and the length and degree of unsaturation of individual acyl chains, enabling characterization of viral membrane composition at both the lipid class and molecular species levels. Following filtration for signal stability and intensity, 362 and 578 individual lipid species were measured in virions produced from MDCK and A549 cells, respectively. Because lipid classes differ in their mass spectrometry-associated response factors, these lipidomic data do not provide absolute lipid abundances. However, they permit comparisons of the relative abundances of a given lipid species or lipid class across samples.

Principal component analysis (PCA) revealed that samples grouped according to virus strain and fraction, suggesting that both factors contribute to defining the virion lipidome (Fig 1C and S2B). For each virus strain, the unfractionated and pellet samples grouped closer to each other than to the supernatant fraction. Fold changes in lipid class abundance comparing the unfractionated or pellet samples with the sphere-enriched supernatant fractions revealed consistent differences across all four virus strains produced in both MDCK and A549 cells (Fig. 1D and S2C). Specifically, the unfractionated and pellet samples contained higher abundances of lipids with cylindrical molecular geometry, such as sphingomyelin (SM) and lactosylceramide (Lac-Cer), as well as phosphatidylcholine (PC), including its plasmanyl (ether-linked [O-]) and plasmenyl (vinyl-ether-linked, plasmalogen [P-]) subclasses (19, 20). In contrast, sphere-enriched supernatant fractions contained higher abundances of curvature-associated lipids, including the anionic lipid phosphatidylglycerol (PG); dihydroceramides (D-Cer), ceramides (Cer), and free fatty acids (FA), which can promote negative curvature, and lysolipids, including lyso-PC and lyso-PG, which promote positive curvature (Fig. 1D and S2C) (19, 43–45). The magnitude of the differences matched the degree of shape enrichment achieved by fractionation (Fig. 1B and S2A). XUd and PR8(Ud-M1) displayed the largest differences in lipid class abundance. Conversely, PR8, which started out more predominantly spherical and was consequently least enriched for filamentous particles following fractionation, exhibited fewer and more modest changes. Notably, fold-change magnitudes were no greater in the pellet–supernatant comparison than in the unfractionated–supernatant comparison. This could reflect filament instability or loss during processing, or particle aggregation causing spherical virions to co-sediment with filaments. We therefore focused the remainder of our analyses on the supernatant and unfractionated samples.

Altogether, these findings reveal significant differences in lipid class composition associated with virion morphology across viral and cellular backgrounds.

### Identification of a lipidomic signature of shape

Lipid class associations with virion shape suggest that polar headgroups may confer biophysical properties favoring specific membrane shapes. However, within each class, acyl chain length and saturation can, together with the headgroup, influence lipid lateral segregation (46), spontaneous curvature (19, 45), and bending elasticity (47), all of which can affect membrane shape.

To identify specific lipid species associated with virion shape across strains and cell types, we performed multivariate regression relating lipid abundance to the proportion of filaments in the supernatant and unfractionated samples. Virus strain was included as a covariate, and the MDCK and A549 datasets were analyzed separately (Fig. S3A). The two datasets shared 67 and 119 lipid species significantly associated with spheres and filaments, respectively (Fig. S3B). Filament-associated lipids were enriched in unfractionated samples and sphere-associated lipids were enriched in supernatant fractions across all four strains (Fig. 2A). Overall, lipid-shape associations depended on lipid class (Fig. 2A and S3), and class-level regression recapitulated these species-level associations (Fig. 2B). Specifically, lipid classes associated with spherical virions have properties that promote membrane curvature. PG, lyso-PC, and lyso-PG have inverted conical geometries that favor positive spontaneous monolayer curvature, potentially enhanced by electrostatic repulsion between the negatively charged PG and lyso-PG headgroups (19). Negatively charged phospholipids overall correlated with spherical morphology (Fig. 2C), as did FA (44) and conical sphingolipids, including ceramides and dihydroceramides (43) (Fig. 2A-B & S3). In contrast, filamentous virions were enriched in SM and PC, including PC (O-) and PC (P-) subclasses, and PE (P-) (Fig. 2 A-B), lipids that can form tightly packed membranes and form ordered membrane domains (26, 48–51). Together, these findings suggest that lipid class physicochemical properties largely underlie species-level associations with virion shape.

**Figure 2.**
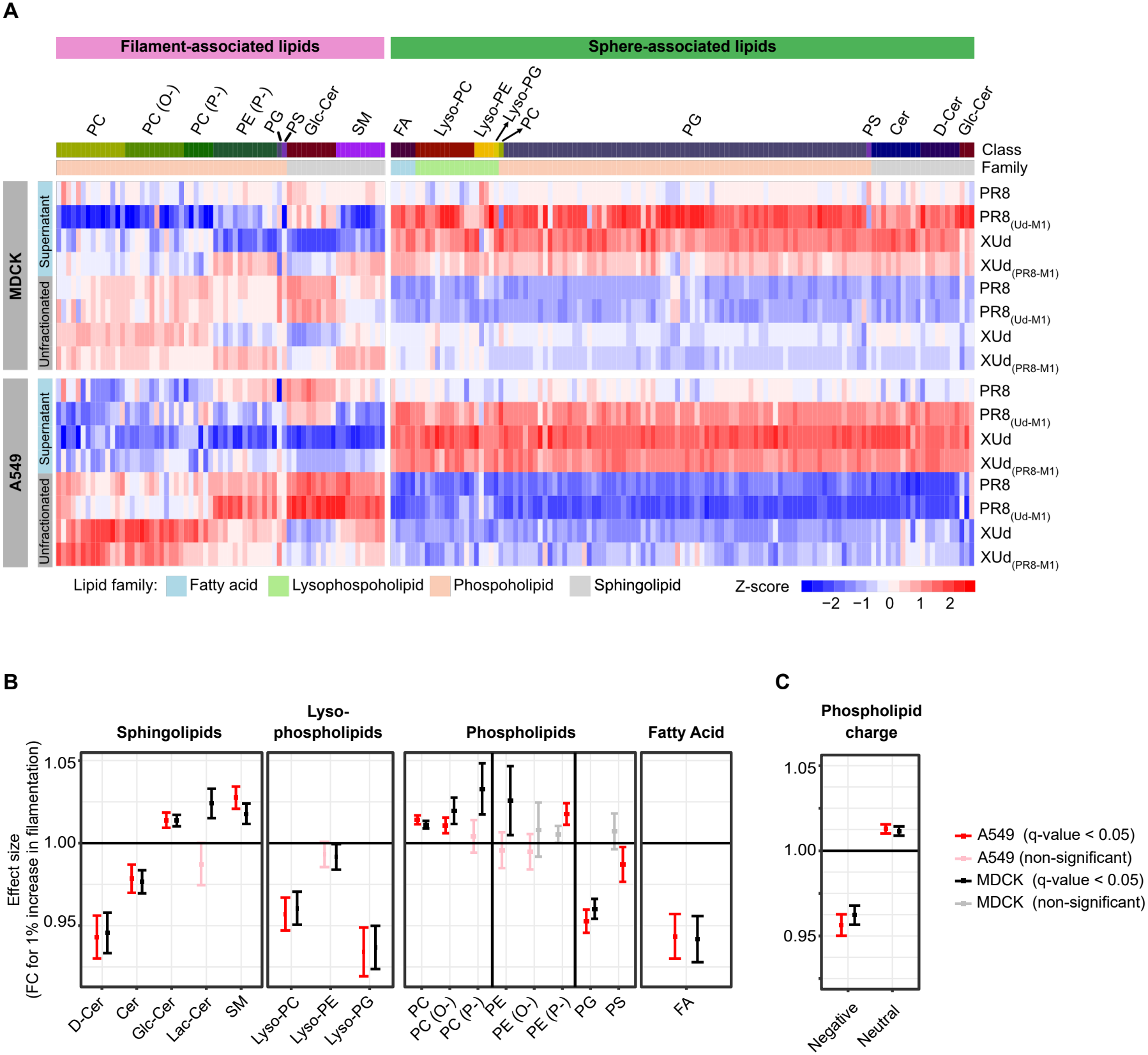
Identification of a lipidomic signature of shape. A) Heatmap displaying the relative enrichment of filament-associated (left; n = 67) and sphere-associated (right; n = 119) lipid species across strains and fractions. Lipid species were included only if multivariate regression revealed significant associations with shape in both the A549 and MDCK datasets (Fig. S3). B) Regression analysis of lipid class abundance versus virion shape. Effect sizes represent the estimated fold change in lipid class abundance per one-percentage-point increase in the proportion of filamentous particles. Values > 1 and < 1 indicate associations with filamentous and spherical morphology, respectively. Virus-producing cells: A549, red; MDCK, black. Lines indicate the 95% confidence intervals. Opaque and transparent lines indicate significant and non-significant associations after multiple-testing correction, respectively. C) As in B, for glycerophospholipids grouped by charge, excluding lysophospholipids.

Notable exceptions to the lipid class-level shape associations were glucosylceramides (Glc-Cer) and PCs, with different species associating with either spherical or filamentous virions in the A549 and MDCK datasets (Fig. S3A). Saturated and mono- or di-unsaturated PC species were associated with filamentous virions, but this association was lost for very long polyunsaturated species and weakened for long monounsaturated species (Fig. S4A). Consistently, PCs with acyl chains shorter than 20 carbons were enriched in unfractionated samples (S4B). Glc-Cer also showed patterns in shape-dependent associations, whereas dihydro-Glc-Cer did not (S4C). Saturated Glc-Cer species correlated with filamentation and were enriched in unfractionated preparations, whereas unsaturated species associated with spherical or filamentous virions at shorter or longer acyl chain lengths, respectively (S4C-D). Together, our results support differential lipid incorporation into filamentous virions, with reduced incorporation of long-chain unsaturated PC species and increased incorporation of Glc-Cer species with saturated or long unsaturated acyl chains.

We further validated our decision to focus on the supernatant and unfractionated samples by performing multivariate regression separately on supernatant–unfractionated and supernatant–pellet datasets, revealing substantial overlap in shape-associated lipids (Fig. S5). However, effect sizes were consistently larger in the supernatant–unfractionated comparison, which also yielded a greater number of significant associations (278 vs. 229 in MDCK and 302 vs. 279 in A549 datasets).

Thus, the supernatant–unfractionated comparison provided greater discriminatory power, while the main lipid–shape associations were recapitulated using the pellet fraction.

Our findings demonstrate that distinct virion morphologies have characteristic envelope lipid composition defining a lipidomic signature of shape. Lipid class molecular geometry appeared to be a major determinant of association with virion morphology. Lipid classes known to form more tightly packed membranes and likely to segregate in Lo phases were preferentially associated with filamentous virions, whereas spherical virions were enriched in negatively charged and curvature-promoting lipid species. These differences suggest that the virion lipidome may contribute to virion shape determination, reflect preferential lipid partitioning into regions of different curvature, or both.

### Viral genetic backbone and infection time influence virion lipid composition

Because virion shape changes during infection (17), we hypothesized that nascent virion lipid composition changes concurrently and in accordance with our above-described virion shape lipid signature. To test this, we performed lipidomic analysis of virions released both early (≤12 h) and late (20–32 h) during high-MOI (6 IU/cell) infections of MDCK cells with PR8, XUd, PR8(Ud-M1), and XUd(PR8-M1).

Virions produced early were more spherical than those produced late (Fig. 3A); this shift was particularly pronounced for XUd and XUd(PR8-M1). PCA of the virion lipidomes revealed grouping by strain, as in Fig. 1C, confirming that virion lipid composition varies by strain (Fig. 3B). PCA further revealed a shared pattern of variation with collection time across strains, indicating that infection time also contributes to variation in virion lipid composition (Fig. 3B). Notably, samples within each collection time grouped by viral genetic backbone rather than M1 gene origin. To assess how viral genotype, infection time, and virion shape contribute to lipidomic variation, we used multivariate linear regression to evaluate each factor while adjusting for the other two. Consistent with the PCA results, all three variables were significantly associated with lipidomic variation, with substantial overlap among the lipid species identified for each factor (Fig. 3C).

**Figure 3.**
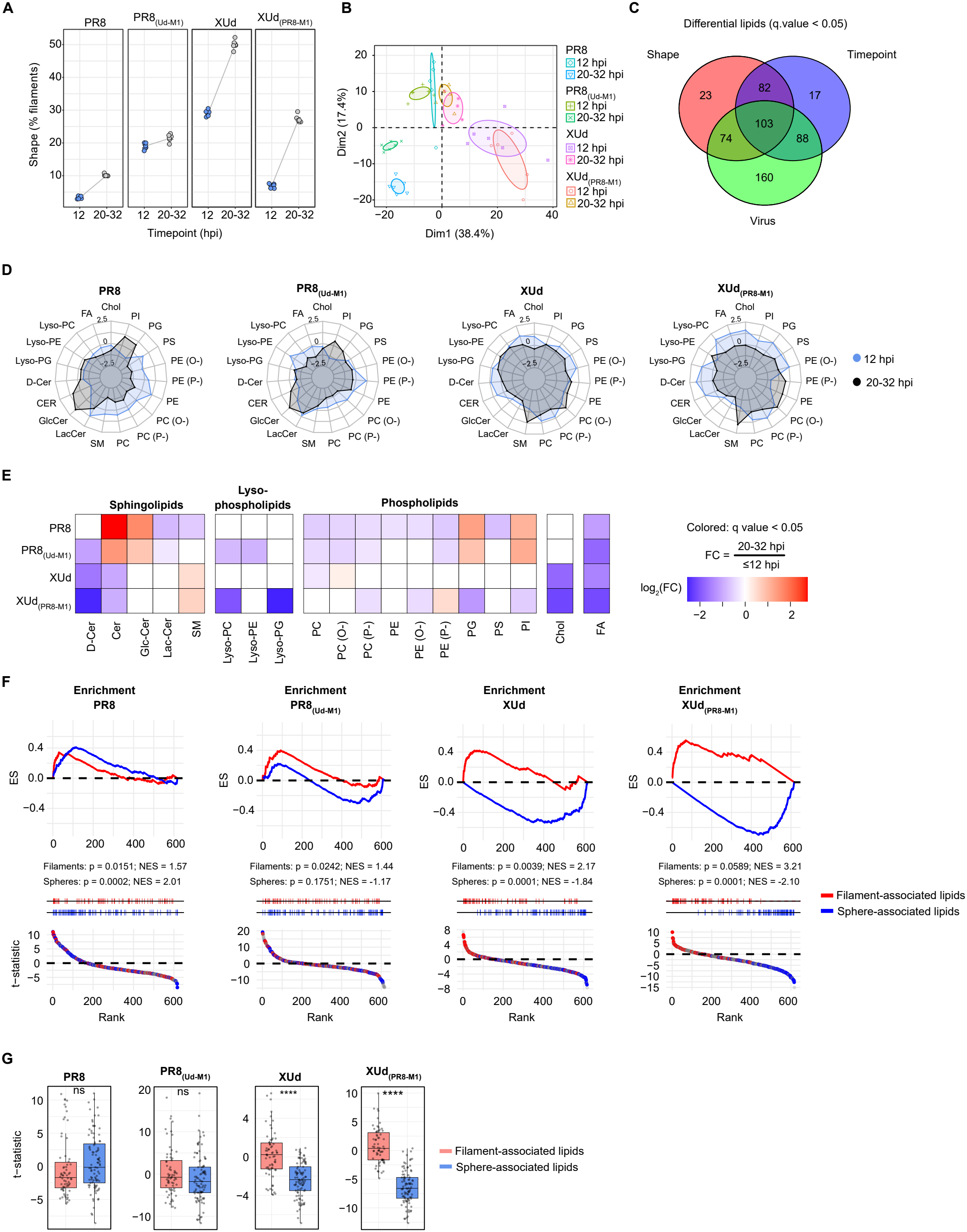
Virion lipid composition shifts over the course of infection toward a filament-associated lipid signature. A) Percentage of filamentous virions measured by flow virometry in virus populations collected early (≤12 hpi) and late (20–32 hpi) during high-MOI (6 IU/cell) infection of MDCK cells. Lines connect the mean values for the two collection intervals. B) PCA of 617 virion lipid species across strains and collection intervals. C) Venn diagram of lipid species associated with virion shape, genetic background, or time post-infection. Multivariate linear regression modeled lipid abundance as the dependent variable, evaluating each association while adjusting for the other two variables. Significance was defined as FDR-adjusted q < 0.05. D) Lipid class abundances in early and late virions, standardized across the complete dataset and shown as Z-scores. E) Heatmap comparing lipid class abundance between early and late virions for each virus strain. Values are log2 FC (20–32 hpi/≤12 hpi). Colored cells indicate significant differences after FDR correction (q < 0.05). F) Lipid set enrichment analysis (LSEA) of longitudinal changes in the virion lipidome. Within each strain, lipid species were ranked by the t-statistic comparing abundances in late versus early virions. Filament- and sphere-associated lipid signature enrichment was quantified using the normalized enrichment score (NES). Positive and negative t-statistics indicate higher abundance in late and early virions, respectively. NES values indicate signature enrichment in the corresponding groups. G) Distribution of t-statistics for filament-associated (red) and sphere-associated (blue) lipid signatures. Six replicate samples were generated per virus and time point. Samples excluded before lipidomic analysis (Methods) were: XUd at 20–32 hpi (n = 1), PR8 at 12 hpi (n = 1), and XUd(PR8-M1) at 12 hpi (n = 1). In D), independent Welch’s t-tests compared late and early samples for each virus strain–lipid class combination. FDR correction was applied separately within each virus dataset. In F), enrichment significance was determined using 10,000 permutations. In G), significance was assessed using a Wilcoxon rank-sum test. ****, P < 0.0001; ns, not significant.

Virion lipidomes remodeled extensively between early and late collections (Fig. 3D & S6A). At both intervals, lipid composition reflected the viral genetic backbone rather than M1 origin. Over the course of infection, virion lipidomes shifted toward filament-associated lipids (Fig. 3E), with significant reductions in cholesterol, FA and Cer and increased SM abundance in XUd and XUd(PR8-M1), the strains with the largest morphological changes. However, early lipidomes did not consistently recapitulate the established lipid-shape associations. Three observations illustrated this mismatch: at 12 hpi, backbone-matched viruses shared key lipid signature features despite different shapes; predominantly spherical PR8 virions showed filament-associated lipid features; and XUd and PR8(Ud-M1) had distinct lipidomic profiles (Fig. 3D & S6A) but similar shape (Fig. 3A). Consistent with this mismatch, substantially fewer lipid species were significantly associated with shape early than late (Fig. S6B).

Altogether, the results identified viral genetic backbone and infection time as major determinants of virion lipid composition, irrespective of M1 origin. The early lipid-shape mismatch and apparent longitudinal lipid-shape correspondence suggest that lipids do not merely follow shape and that the relative contributions of shape regulators may differ between early and late infection stages.

### Virion lipidome shifts towards filament-associated lipids over time

We next tested whether virion lipid composition shifted toward the filament-associated lipidomic signature during infection using lipid set enrichment analysis (LSEA), analogous to gene set enrichment analysis (52). Within each strain, we ranked virion lipid species by early-to-late abundance changes and assessed enrichment of the filament- and sphere-associated sets from Figure 2A (Fig. 3F,G). We found both a significant enrichment of filament-associated and depletion of sphere-associated lipids in XUd and XUd(PR8-M1) virions (normalized enrichment scores [NES]: filament-associated, NES = 2.17 and 3.21; sphere-associated, NES = −1.84 and −2.10, respectively) (Fig. 3F,G). Notably, PR8 and PR8(Ud-M1) also showed a significant though less pronounced enrichment of filament-associated lipids (NES = 1.57 and 1.44, respectively), which in PR8 coincided with a significant enrichment of sphere-associated lipids (NES = 2.01). These findings are consistent with the greater increase in the proportion of filaments in XUd and XUd(PR8-M1) and implicate the balance between sphere- and filament-associated lipids in longitudinal shape regulation.

To further assess longitudinal lipid-shape relationships, we used multivariate linear regression to relate lipid species abundances to virion shape, adjusting for time post-infection and virus strain (Fig. S7). The resulting associations mirrored those from shape-enriched fractions (Fig. 2A and S3), with SM and plasmenyl-PE associating with filamentous, and Cer, D-Cer, lysolipids, and PG with spherical virions (Fig. S7). A notable difference was observed for glucosylceramides, whose association with virion shape differed from the earlier analysis. Detailed analysis revealed that long-chain SM species, particularly saturated C24 and C26 species, exhibited the strongest positive associations with filamentation (Fig. S7, S8A). Consistent with this, XUd and XUd(PR8-M1) virions showed increased abundances of these SM species late in infection, whereas PR8 virions showed a reduction (Fig. S8B). Moreover, within the SM class, C22 and C24 species became more abundant relative to the predominant C16 species for all strains late in infection (Fig. S8C). PC-shape associations also varied with acyl chain composition: shorter, saturated PC species were positively associated with filamentation, whereas long-chain polyunsaturated species were negatively associated (Fig. S7, S8D). Over time, virions from all strains showed reductions in long-chain polyunsaturated PC species, and XUd and XUd(PR8-M1) showed increases in di-saturated PC species (Fig. S8E). Increased abundance of longer-chain and saturated species could alter lipid lateral segregation and Lo/Ld phase composition. By increasing the thickness mismatch between coexisting Lo and Ld phases, these lipids could favor Lo domain growth and coalescence to reduce line tension at domain boundaries (46). These changes could therefore reflect alterations in membrane domain organization within virions.

Altogether, the longitudinal lipidomic remodeling in viral envelopes observed during infection is consistent with a progressive shift toward the lipidomic profile of filamentous virions.

### Infected-cell lipid remodeling is associated with progeny virion shape

Virions acquire envelope lipids from the infected-cell PM through passive incorporation, selective sorting, or budding from compositionally distinct sites. To assess whether cellular lipid changes could account for virion lipid remodeling (Fig. 3), we examined longitudinal lipid remodeling in matched infected cells (Fig. 4). Mock-infected cells served as a reference for longitudinal cellular changes, and each sample was evaluated relative to mock-infected cells at 0 hpi. Both infected and mock-infected cells underwent extensive lipidomic remodeling over time, with some changes shared and others specific to infected cells (Fig. 4A). Shared across infected but not mock-infected cells was a marked reduction in lyso-PC and an increase in Lac-Cer. XUd- and XUd(PR8-M1)-infected cells showed increased SM, Cer, PC (O-) and PE (O-) and decreased PG, PE, and lyso-PG at 32 hpi. In contrast, PR8- and PR8(Ud-M1)-infected cells mostly paralleled those in mock-infected controls and showed increased Glc-Cer, lyso-PE, and PG and decreased DAG, PC (P-), and PC (O-). These findings indicate that infection induces both shared and strain-specific remodeling of the cellular lipidome.

**Figure 4.**
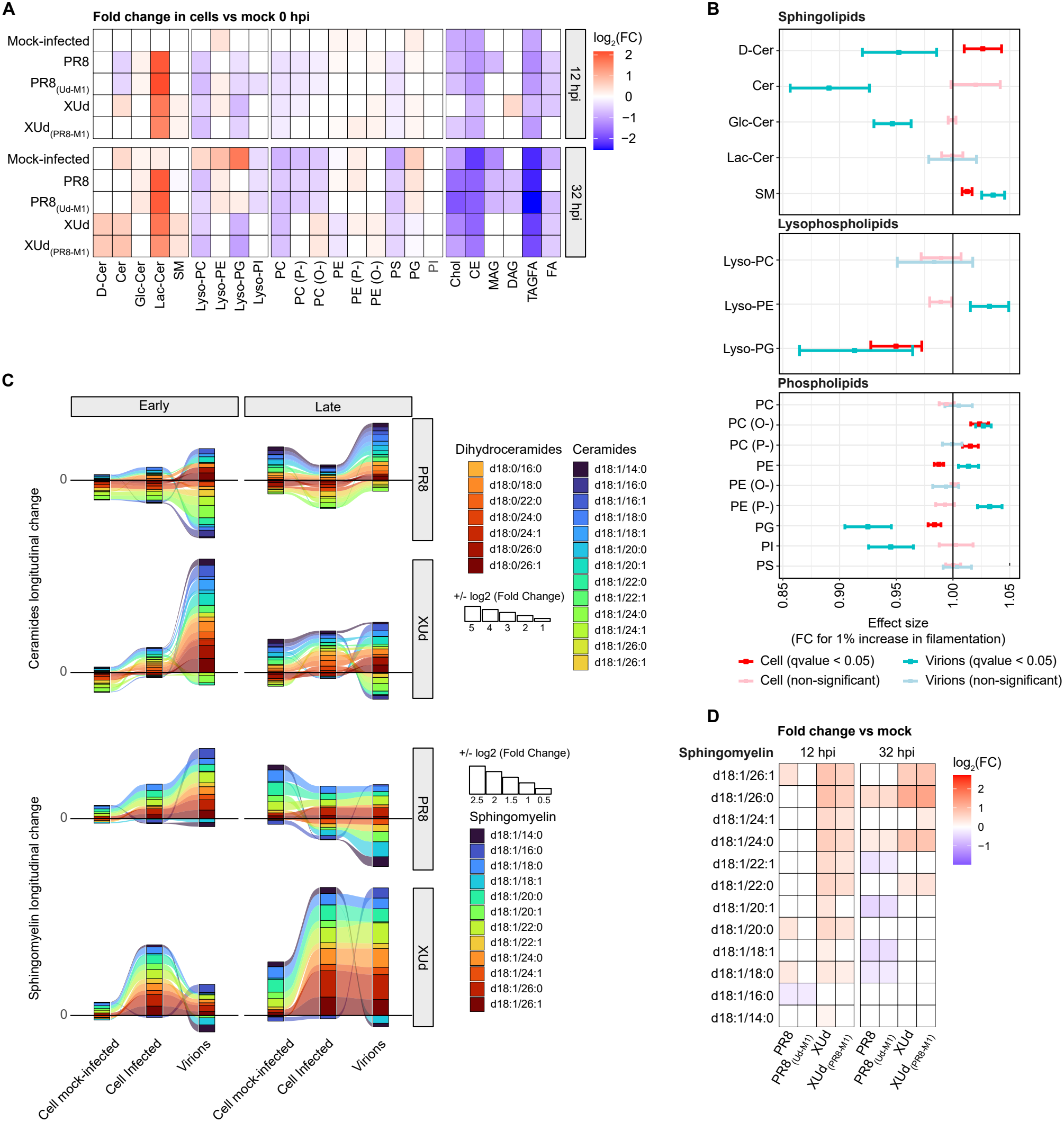
Cellular and virion lipidomes: longitudinal changes and association with virion shape. A) Longitudinal changes in lipid class abundance in infected and mock-infected MDCK cells relative to mock-infected cells at baseline (0 hpi). Values are log2 FC relative to baseline. Colored cells indicate significant differences after FDR correction (q < 0.05). B) Multivariate linear regression evaluating the association between virion morphology and lipid composition in released virions (blue) and infected MDCK cells (red). Effect sizes represent the estimated fold change in lipid class abundance per one-percentage-point increase in the proportion of filamentous particles. Lines indicate the 95% confidence intervals. Opaque and transparent lines indicate significant and non-significant associations after multiple-testing correction, respectively. C) Alluvial plots showing abundance changes in individual ceramide and sphingomyelin species relative to mock-infected cells at 0 hpi. Samples: infected and mock-infected cells (early, 12 hpi; late, 32 hpi), and PR8 and XUd virions (early, ≤12 hpi; late, 20–32 hpi). Box heights represent log2 FC; positive and negative values indicate increased and decreased abundance, respectively. D) Heatmap comparing abundances of individual sphingomyelin species between infected and mock-infected cells at 12 hpi (left) and 32 hpi (right). Values are log2 FC (infected/mock-infected). Colored cells indicate significant differences after FDR correction (q < 0.05). Virion samples were from Figure 3, with matched cellular samples collected for each virus and time point. One PR8-infected cellular sample at 32 hpi was excluded before lipidomic analysis (Methods). For A) and D), independent Welch’s t-tests were performed separately for each combination of virus strain and lipid class (A) or sphingomyelin species (D). FDR correction was applied separately within each virus dataset.

We compared cellular and virion lipid-shape associations using multivariate linear regression at the lipid species (Fig. S9) and class (Fig. 4B) levels, adjusting for infection time and virus strain. Cellular lipid-shape associations mirrored those in virions for several lipid classes, consistent with incorporation according to cellular lipid availability. Specifically, SM and PC (O-) were associated with filamentous progeny, whereas PG and lyso-PG were associated with spherical progeny (Fig. 4B and S9). In contrast, Cer, D-Cer, PE, and PE (P-) exhibited opposing associations between cells and virions (Fig. 4B and S9). For example, Cer and D-Cer had higher relative abundances in cells producing more filamentous virions but lower relative abundances in filamentous virions themselves. This pattern could reflect Cer and D-Cer localization away from budding sites or the non-PM membranes, reduced incorporation into filamentous virions, preferential incorporation into spherical virions, or a combination of these.

D-Cer, Cer, and SM showed distinct temporal relationships between the cellular and virion lipidomes (Fig. 4C). Relative to mock-infected cells at baseline, ceramide abundance was higher in XUd-infected cells but lower in PR8-infected cells at both intervals (Fig. 4A,C). Despite these cellular patterns, Cer and D-Cer relative abundances decreased in XUd virions from the early (≤12 hpi) to the late (20–32 hpi) collection interval but increased in PR8 virions (Fig. 4C). SM showed a distinct temporal pattern. Late in XUd infection, cellular SM abundance increased, particularly for C22, C24, and C26 species, which also increased in 20–32 hpi virions (Fig. 4C,D). Cellular SM changed only modestly during PR8 infection, whereas PR8 virions showed reduced SM incorporation during the same interval. These observations agree with the regression analyses identifying long-chain SM species in viral envelopes (Figs. S7, S8) and infected cells (Fig. S9) as the strongest positive correlates of filamentation. Accordingly, cells infected with XUd and XUd(PR8-M1), the strains exhibiting the greatest increase in filamentation over time, showed the greatest enrichment of long-chain SM species late in infection (Fig. 4D).

Altogether, cells undergo extensive lipidomic remodeling over the course of infection. The cellular lipidome was associated with the progeny virion shape, although in ways that did not always parallel the virion lipid-shape associations. These results suggest that changes in the cellular lipid environment may contribute to variation in virion lipid composition and shape.

### The cell of origin influences virion lipid composition

PR8 and XUd produce similarly spherical virions in Calu-3 cells despite their distinct shapes in MDCK cells (17). To address whether this shared phenotype is associated with their lipid composition, we performed lipidomic analysis of PR8 and XUd virions released from Calu-3 cells both early (≤12 h) and late (12–32 h) during high-MOI (6 IU/cell) infections.

As expected, PR8 and XUd infections produced predominantly spherical progeny early, with only 7% and 3% filamentous virions, respectively, increasing to approximately 20% and 15% late (Fig. 5A). PCA of the virion lipidomes revealed grouping of samples by timepoint, revealing longitudinal lipidome remodeling also in Calu-3 cells (Fig. 5B). LSEA revealed strong enrichment of filament-associated lipids and depletion of sphere-associated lipids over time in both strains, with greater filament-associated enrichment in PR8 (Fig. 5C).

**Figure 5:**
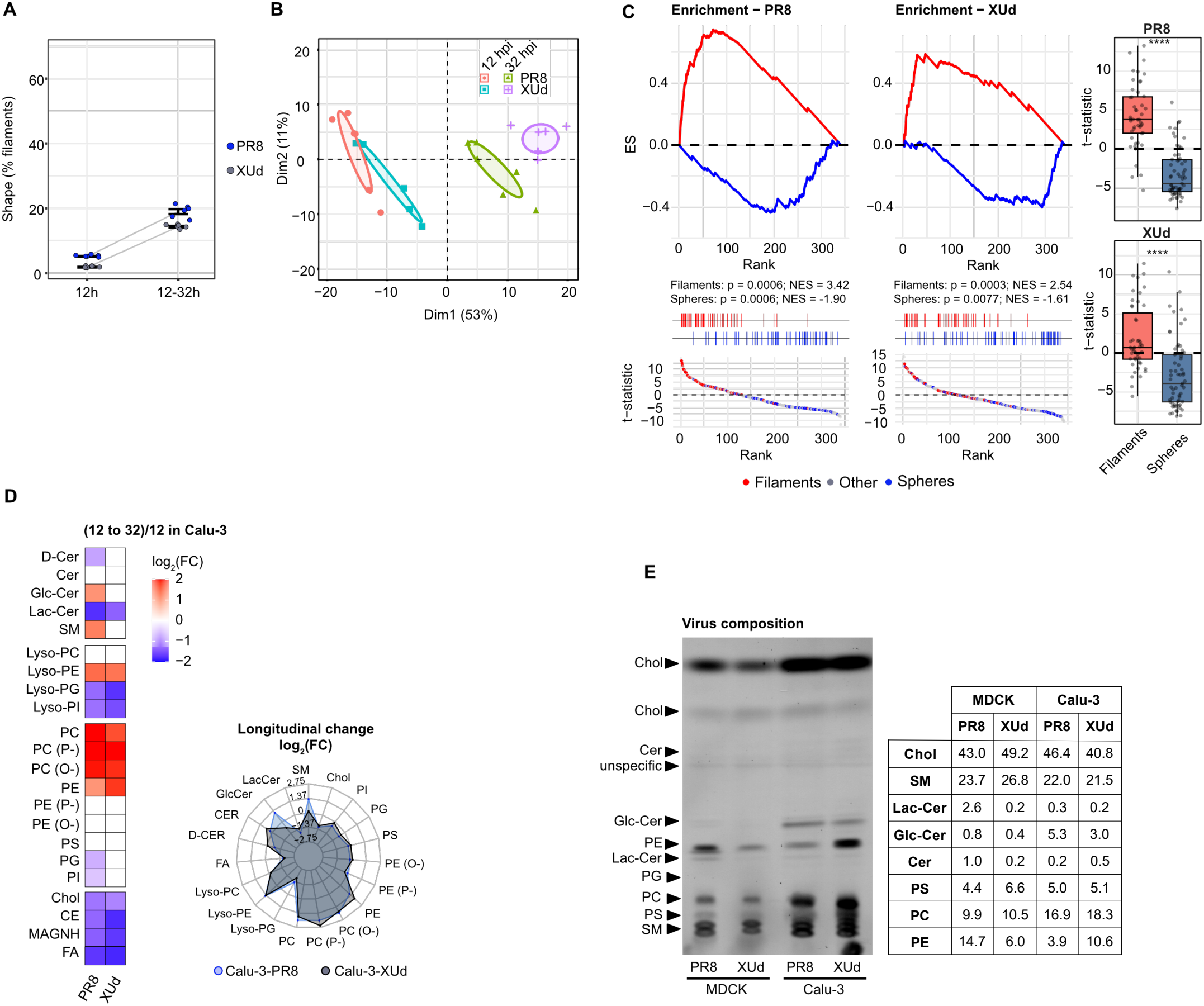
Cell of origin contributes to virion lipid composition. A) Percentage of filamentous virions measured by flow virometry in virus populations produced early (≤12 hpi) and late (12–32 hpi) during high-MOI (6 IU/cell) infection of Calu-3 cells. Lines connect the mean values for the two collection intervals. B) PCA of 341 virion lipid species across both strains and collection intervals. C) LSEA of longitudinal changes in the virion lipidome. Within each strain, lipid species were ranked by the t-statistic comparing abundances in late versus early virions. Filament- and sphere-associated lipid signature enrichment was quantified using the NES (left). Distribution of t-statistics for filament-associated (red) and sphere-associated (blue) signatures (right). D) Longitudinal changes in lipid class abundance in Calu-3-derived PR8 and XUd virions. Heatmap and radar plot values are log2 FC (12–32 hpi/≤12 hpi). In the heatmap, colored cells indicate significant differences after FDR correction (q < 0.05). E) High-performance thin-layer chromatography (HPTLC) analysis of lipids extracted from MDCK and Calu-3-derived virions collected at 32 hpi. Lipid band intensities were quantified by densitometry, and lipid identities were assigned using internal standards. Six virion and matched cellular samples were generated for each virus strain and time point. MDCK samples were from Figures 3 and 4. One XUd virion sample (≤12 hpi) from Calu-3 cells was excluded before lipidomic analysis (Methods).

Calu-3-derived PR8 and XUd virions also showed highly similar longitudinal lipid class remodeling patterns (Fig. 5D). The principal strain-specific difference was a greater increase in SM and Glc-Cer in PR8 virions. This high degree of similarity contrasts with the strain-dependent lipidomic remodeling observed in MDCK-derived virions. The combined results are consistent with increased filamentation in both strains (Fig. 5A) and indicate that the lipidomic signature of virion shape is conserved across producer cell types even when the predominant progeny shapes differ.

To compare the absolute abundance of the main lipid classes between Calu-3- and MDCK-derived virions, we used thin-layer chromatography (TLC) to analyze virions produced during 32 h of high-MOI (6 IU/cell) infections (Fig. 5E). TLC failed to detect low-abundance lipid classes in virions, including PG, ceramides, and lysolipids, which were correlated with spherical virions, but otherwise reproduced strain-specific differences identified within each producer system. In MDCK cells, PR8 virions contained higher levels of Glc-Cer and Lac-Cer and lower levels of SM than XUd virions, whereas in Calu-3 cells, PR8 virions contained higher levels of Glc-Cer and lower levels of PE. TCL also revealed cellular-level differences and similarities. For example, Calu-3-derived virions contained higher proportions of Glc-Cer and PC than virions produced in MDCK cells. In virions from both cell types, SM and cholesterol together accounted for approximately 70% of the total lipid signal. This composition differed substantially from that of the corresponding producer cells, which contained a greater proportion of PE and PC (Fig. S10), and was consistent with previous reports showing enrichment of IAV virions in PM lipid raft domains (22).

Additional cell type-dependent variation in virion lipid composition was evident in the distributions of SM and Glc-Cer species (Fig. S11). At 12 hpi, Calu-3-derived virions contained predominantly short-chain SM and Glc-Cer species with C16:0 SM and C16:0 Glc-Cer accounting for more than 75% of their respective lipid classes. In contrast, MDCK-derived virions contained 60% and only 30% of C16:0 SM and C16:0 Glc-Cer, respectively. At late infection stages, the proportion of long-chain Glc-Cer increased for virions produced in both cell lines, but long-chain SM species only increased over time in XUd-infected MDCK cells and their released virions. In sum, Calu-3-derived virions contained higher proportions of short-chain SM and Glc-Cer species than MDCK-derived virions.

Together, these results identify the producer cell type as an additional determinant of virion lipid composition and suggest that many lipids associated with spherical shape are present at low relative abundances in virions.

### Altering the cellular lipid environment redirects viral assembly

The correspondence between cellular and virion lipidomes and their association with shape suggest that PM lipid availability, abundance, or organization may contribute mechanistically to IAV assembly and budding. To test this hypothesis, we manipulated cellular lipid composition and quantified virion shape by flow virometry. We first pharmacologically inhibited key enzymes in the sphingolipid biosynthetic pathway. MDCK cells infected with PR8, XUd, PR8(Ud-M1) or XUd(PR8-M1) at high-MOI (6 IU/cell) were treated after viral entry and throughout the remainder of infection with D609, which inhibits sphingomyelin synthase (SMS) and PC-PLC and decreases the cellular sphingomyelin-to-ceramide ratio (33, 53); eliglustat, an inhibitor of UDP-glucose ceramide glucosyltransferase (UGCG), which catalyzes the conversion of ceramide to glucosylceramide; or myriocin, which inhibits serine palmitoyltransferase (SPTLC1–3) and reduces cellular SM levels (54). Treatment with D609 reduced both viral yield and the proportion of filamentous virions produced by all four strains at both 22 and 46 h post-infection (Fig. 6A and S12A). Myriocin similarly reduced filament formation but did not affect overall virion production (Fig. 6A and S12A). In contrast, eliglustat had no detectable effect on either virion shape or yield. These findings provide functional evidence that sphingolipid metabolism and availability contribute to IAV shape regulation and support a role for the cellular sphingomyelin-ceramide balance in filament formation.

**Figure 6.**
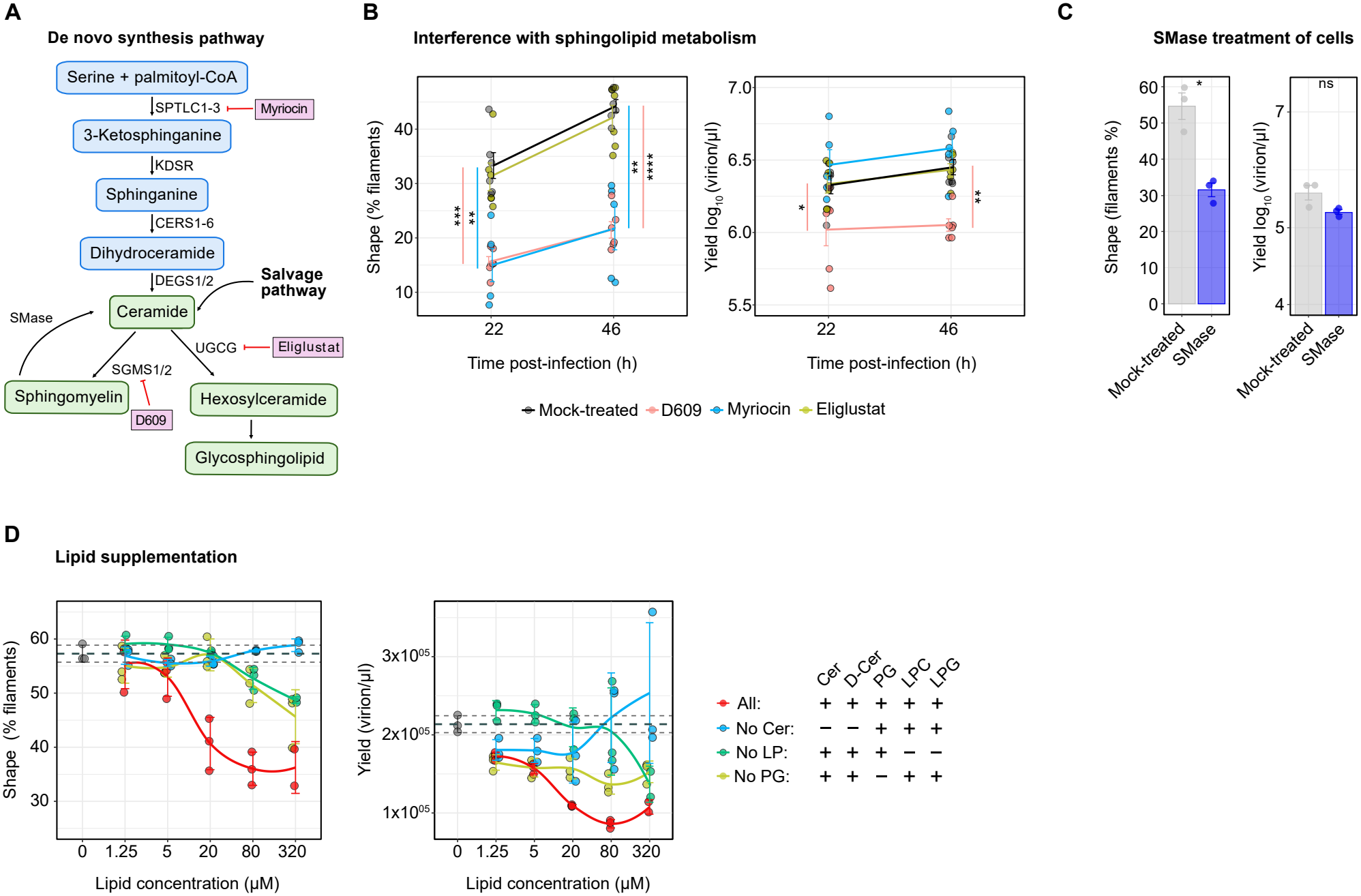
Altering the cellular lipid environment changes virion shape. A) Sphingolipid synthesis pathway and pharmacological targets: D609 inhibits sphingomyelin synthase (SMS); eliglustat inhibits UDP-glucose ceramide glucosyltransferase (UGCG); myriocin inhibits serine palmitoyltransferase (SPTLC1–3). B) Percentage of filamentous virions and viral yield from high-MOI XUd-infected MDCK cells treated with D609 (n = 6, orange), myriocin (n = 5, blue), eliglustat (n = 6, green), or mock-treated (n = 6, black). Media was replaced and drug added at 4 and 22 hpi; supernatants were collected at 22 and 46 hpi. (C) Percentage of filamentous virions and viral yield from high-MOI XUd-infected MDCK cells treated with neutral sphingomyelinase (SMase) from 22 to 23 hpi, followed by washing and medium replacement. Supernatants were collected from 23 to 24 hpi and analyzed by flow virometry. n = 3 independent experiments. (D) XUd-infected cells were supplemented for 1 h with lipids associated with spherical virions: an equimolar mixture of ceramide (18:1/18:0), dihydroceramide (18:0/18:0), PG (18:0/18:0), Lyso-PG (18:1), and Lyso-PC (16:0), or the indicated lipid combinations. Virus-containing supernatants were collected during the subsequent hour and analyzed by flow virometry. Error bars, SD; horizontal dashed lines, untreated control mean ± 1 SD. n = 3 independent experiments. In B) and C), treatments were compared with time-matched untreated controls using two-sided Welch’s t-tests. Error bars indicate the standard error of the mean. *, P < 0.05; **, P < 0.01; ***, P < 0.001; ****, P < 0.0001; ns, not significant.

We next altered cellular SM-ceramide balance by treating MDCK cells with recombinant neutral sphingomyelinase (SMase) during established high-MOI infection. Cells were treated for 1 h and progeny produced during the subsequent hour were analyzed. SMase reduced the proportion of filamentous XUd virions (Fig. 6B) but did not have a significant effect on the shape of PR8, PR8(Ud-M1), or XUd(PR8-M1) virions (Fig. S12B).

Lastly, we directly manipulated PM lipid composition by supplementing XUd-infected MDCK cells for 1 h during established infection with an equimolar mixture of ceramide (18:1/18:0), dihydroceramide (18:0/18:0), PG (18:0/18:0), lyso-PG (18:1), and lyso-PC (16:0). These species represent the five main sphere-associated lipid classes (Fig. 2B) and were each significantly associated with shape in the species-level regression analysis (Fig. S3). Lipid supplementation produced a dose-dependent reduction in the proportion of filamentous virions (Fig. 6D). Removing either PG or the lysolipids from the mix weakened this effect, whereas omission of ceramides completely abolished it (Fig. 6D). These findings support a central role for ceramides in virion shape regulation as well as contributions from other lipid classes identified by lipidomics, including PG and lysolipids.

Altogether, manipulating the cellular lipid environment redirected IAV assembly in accordance with the shape-associated lipidomic signature, providing functional evidence that membrane lipids contribute to IAV budding and virion morphogenesis.

## DISCUSSION

In this study, we show that the IAV lipidome varies within and across virus populations and is influenced by viral strain, time post-infection, producer cell type, and virion shape. We identify a lipidomic signature of virion shape and provide evidence that specific cellular lipids contribute mechanistically to determining the shape of budding virions. Lipid composition thus emerges as both a contributor to virion shape diversity and an underappreciated source of viral phenotypic variability.

Our broad targeted lipidomic approach enabled unprecedented coverage of glycerophospholipids and sphingolipids in purified virion samples, measuring hundreds of individual lipid species with resolution of acyl chain length and degrees of unsaturation. Across shape-enriched virion samples from MDCK and A549 cells, lipid-shape associations largely grouped by lipid class, suggesting that class-specific physicochemical properties, such as charge and molecular geometry, may underlie these patterns. Lipids with cylindrical molecular geometries that favor tight membrane packing, including SM, PC and plasmenyl-PE, were associated with filamentous virions, whereas lipids with conical or inverted-conical geometries, such as lysolipids and ceramides, were associated with spherical virions. Lyso-PCs, the most efficient generators of positive curvature in monolayers (45), were strongly associated with spherical shape. Lipid molecular geometry may thus be an important factor in shaping virion membranes.

Our approach does not resolve leaflet-specific lipid composition, preventing us from determining how lipid organization within leaflets and leaflet surface-area differences contribute to membrane shaping and virion morphology. Nevertheless, we infer plausible models of virion membrane organization in virions with different shapes. Consistent with previous reports, cholesterol and sphingomyelin were predominant virion lipids (22), supporting a raft-like membrane composition likely to form a Lo phase. Nonetheless, IAV membranes contain coexisting Lo and Ld phases (42). Differences in thickness between Lo and Ld phases generate a hydrophobic mismatch at domain boundaries, which is buffered by the elastic deformation of the surrounding lipids. This deformation creates line tension at the perimeter of the domains, which is minimized by the coalescence of ordered domains (46). Filamentous virions contained more SM and a higher proportion of long-chain SM species, whereas spherical virions contained less SM, a higher proportion of shorter-chain SM species, and more PG, ceramides, and lysolipids. Higher SM abundance, particularly enrichment in long-chain species, may increase the thickness mismatch between coexisting Lo and Ld phases, potentially favoring larger Lo domains whose higher bending rigidity could help stabilize elongated filamentous structures (27, 55). Conversely, in spherical virions, a smaller thickness mismatch could favor smaller Lo domains. Lysolipids, even at low concentrations, could further promote this by acting as lineactants that reduce line tension at domain boundaries (56). Consistent with these principles, populations with predominantly spherical virions produced at early time points and in Calu-3 cells contained predominantly short-chain C16 sphingomyelin species. Together, we propose a model in which the balance between Lo- and Ld-promoting membrane components contributes to virion shape. Sphere-associated lipids may favor Ld phase formation, while their depletion, together with enrichment in Lo-promoting lipids, could favor extended Lo domains that support filament formation.

Changes in the cellular lipidome correlated with the progeny virion shape, but the associations did not always match those observed in virions. Although our analysis of the cellular lipidome is not restricted to the PM, comparison of cellular and virion lipidomes provides insights into how PM lipid organization may influence progeny virion shape. Virion SM species appear to reflect cellular relative abundances, whereas ceramides show opposing trends between cells and virions. Our findings support a model in which virion shape depends on the size and organization of pre-existing Lo and Ld phases at the budding site, with Lo phases being less favorable for membrane fission. M2, which localizes to the boundaries between Lo and Ld domains in model membrane systems, has been proposed to mediate membrane scission (41). Accordingly, the timing of the scission of a budding particle could depend on the establishment of a Lo/Ld boundary at the budding neck, where M2-mediated scission could occur. Sphere-associated lipids could facilitate the scission event leading to the formation of shorter particles. For instance, the generation of lysolipids and FA can promote transient membrane thinning, pores, and curvature stress at the budding neck, which could facilitate scission (44). Even at low concentrations, lysolipids can create interleaflet asymmetry that favors membrane curvature and fission (57–59), as exploited in physiological membrane-remodeling processes that promote vesicle formation (60). Similarly, ceramides have been implicated in membrane deformation and vesicle budding (61). Ceramides may disrupt lipid rafts, promote negative curvature favoring budding-neck constriction, or self-associate destabilizing membranes and facilitating permeation and fusion processes (43, 62). Altogether, our findings point to a relationship between the cellular lipidome, the budding process, and the shape and composition of progeny virions.

Although our findings highlight lipid contribution to virion shape, membrane remodeling involves coordinated interactions among lipids and viral and host proteins. Cellular actin organizes membrane microdomains and HA clusters at the PM (63), can be incorporated into virions (64), and is required for the budding of filamentous virions (16, 65). Viral HA contains three palmitoylations which insert into the inner leaflet of the viral membrane and contribute to the generation of curvature required for VLP budding (66). Both HA palmitoylation and TM domains are important for its association with rafts, and modification or deletion of these regions alters particle morphology (23, 67–69) and leads to viral particles with reduced levels of raft-associated lipids (23). M1 binding to anionic lipids may promote assembly (70, 71), while interactions between M2 and cholesterol may facilitate scission at the budding neck (41, 72). The contributions of these interactions remain incompletely defined for IAV and unresolved in this study. Limitations in the lipid extraction and lipidomic detection of phosphoinositides and cholesterol prevented us from comparing their abundances across shape-enriched samples. Future studies should investigate how cholesterol distribution and interactions with surrounding lipids and proteins contribute to budding and virion shape.

Altering the cellular lipidome can redirect virion assembly and morphology, supporting an active lipid contribution beyond passive incorporation into membranes with different curvature. Other perturbations that affect virion shape may act by altering cellular lipid composition or membrane domain organization. For example, hypotonic shock, which promotes filament formation (17), may induce changes in sphingolipid metabolism (73) or lead to flattening of SM-rich caveolae into the PM to relieve membrane tension (74). Similarly, membrane domain reorganization may underlie altered virion assembly upon antibody binding to IAV proteins at the PM (75).

Virion assembly may be highly dynamic over the course of a natural infection. In vivo, the virus can infect multiple cell types with distinct and changing phenotypes, and these cells may further remodel their lipid composition and shape in response to innate immune stimulation (76, 77). Any condition that alters lipid metabolism could influence the final composition and shape of virions, opening a largely unexplored area with potential implications for IAV persistence, transmission, and disease. For example, membrane composition may influence the efficiency of viral entry and endosomal fusion (78, 79), and lipid lateral organization may modulate the incorporation and spatial distribution of viral glycoproteins (3). The composition of lipid nanoparticles modulates gene delivery and inflammatory responses (80), and virion lipid composition may similarly influence these processes during natural infection. In sum, our demonstration of substantial variation in virion lipid composition provides a framework for investigating the functional consequences of this previously underappreciated dimension of IAV heterogeneity.

In sum, this study expands the scope of viral physical heterogeneity to include membrane composition, a feature that might be shared across pleomorphic viruses, and establishes the foundations to study how virion membrane organization contributes to virus biology, persistence, and pathogenesis.

## MATERIALS AND METHODS

### Cells

Madin-Darby canine kidney (MDCK)-2,6-sialtransferase (SIAT1) cells (Sigma-Aldrich), human embryonic kidney (HEK)293T cells (ATCC), and A549 (ATCC) cells were propagated in DMEM medium (Gibco) supplemented with 10% FBS (Atlas Biologicals). 1 mg/mL G418 sulfate (Gold Biotechnology) was included in the growth media every other passage to maintain selection for α-2,6-sialyltransferase expression in MDCK-SIAT1 cells. Expi293F cells, a gift from Theodore Pierson (NIH/VRC), were propagated in Expi293 Expression Medium (Thermo Fisher) and used for HC19 antibody expression. Calu3 cells (ATCC) were propagated in EMEM medium (Quality Biologicals) supplemented with 20% FBS. All cells were propagated at 37 °C with 5% CO2 and 100% humidity.

### Viruses

PR8 (A/Puerto Rico/8/34) and XUd (A/Udorn/307/72 with X31 HA) viruses were generated using an 8-plasmid, pHW-based reverse genetics system (81). All WT PR8 pHW plasmids and the X31 HA pHW plasmid were generously provided by Drs. Erich Hoffmann, Richard Webby, and Robert Webster (St. Jude). The remaining seven Udorn gene segments and the M1 gene-swap constructs pairing Udorn M1 with PR8 M2 or PR8 M1 with Udorn M2 were synthesized and cloned into the pHW backbone.

Following primary rescue in HEK293T–MDCK-SIAT1 cocultures, XUd was passaged in Calu-3 cells and PR8, PR8(Ud-M1), and XUd(PR8-M1) viruses were passaged in MDCK-SIAT1 cells at an MOI of 0.002 IU/ml in OptiMEM (Thermo Fisher) supplemented with 1 µg ml^−1^ TPCK-trypsin (Sigma-Aldrich). Infectious viral titers were determined using a flow cytometry-based infectivity assay, in which IAV nucleoprotein-positive cells were quantified to calculate infectious units (17). Viral particle concentrations were measured by flow virometry. All work with IAV strains was approved by the Institutional Biosafety Committee (IBC) and performed in a Biosafety Level 2 laboratory (BSL-2; Registration #RD-23-IV-10).

### Antibodies

Hybridoma producing anti-influenza virus HA antibody Sb H36-26 was a gift from Jonathan Yewdell (NIH/NIAID). Hybridoma producing anti-influenza virus nucleoprotein monoclonal antibody HB65 was obtained from ATCC (H16-L10-4R5). The expression vectors (modified pVRC8400) for HC19 IgG heavy and light chains were a gift from S. C. Harrison (Harvard Medical School). Expressed HC19 was produced by transient transfection of Expi293F cells with ExpiFectamine™ 293 Transfection reagent (Gibco) (0.4 μg heavy chain DNA, 0.6 μg light chain DNA per 3 × 10^6^ cells) and collected from the cell culture supernatant at 4–7 days post-transfection. Antibodies from hybridomas and HC19 IgG were purified using protein G resin (Cytiva) and concentrated and buffer-exchanged into PBS or PBS containing 10% glycerol using a 100 kDa Amicon Ultra Centrifugal Filter (Sigma-Aldrich).

### Antibody labelling

Lyophilized DyLight550 (DL550, Thermo Fisher) NHS ester dyes were resuspended in anhydrous dimethyl sulfoxide (Sigma-Aldrich). Labeling was performed with a 100:1 molar ratio of dye to antibody in 100 mM sodium bicarbonate buffer for 1 h at room temperature, followed by passage over a Macro SpinColumn packed with G25 packing material (Harvard Apparatus) in PBS. Conjugated antibodies were further purified by size exclusion chromatography on a Superdex 200 increase 10/300 column (Cytiva). Labeled antibody concentrations were calculated using absorbance at 280 nm and 557 nm.

### Flow virometry

Flow virometry was done as described previously (17). Briefly, DyLight550-labeled H36-26 IgG2a was used for PR8-HA staining and HC19 IgG2a for X31-HA staining. Stock solution (see *Fluorescently labeled antibody* above) was diluted to 50 nM in HNE20 (20 mM HEPES NaOH pH 7.4, 150 mM NaCl and 0.2 mM EDTA) with 0.2% BSA. Infected-cell supernatants and sucrose-purified samples were left undiluted or diluted up to 1:10 in HNE20 and combined with antibody at 1:1 dilution. Binding reactions were incubated at room temperature in the dark for 1 h, then diluted 1:250 in HNE20 in 96-well plates (Brandtech) pre-rinsed with HNE20 with 0.2% BSA and twice with water(82). Flow virometry was performed using the CytoFLEX S platform (Beckman Coulter). Samples were triggered on the violet side-scatter area and acquired for 5-10 min or until acquiring 25,000 events in the virus particle gate (Fig. S1). Analysis was performed in Cytexpert 2.5 or FlowJo V10.

### Small-scale infections for sphingolipid metabolism disruption, sphingomyelinase treatment, and lipid supplementation

MDCK-SIAT1, A549, or Calu-3 cells were grown in 24-well plates at 37°C until they formed a confluent monolayer. Cells were washed twice with HBSS (Thermo Fisher), and 35 μL of virus diluted in OptiMEM (Thermo Fisher) was added at MOI = 6 IU/cell and incubated at room temperature for 1 hour with frequent shaking. After attachment, cells were washed twice with HBSS (Thermo Fisher), and 300 μL of OptiMEM (Thermo Fisher) was added. Trypsin was omitted to inhibit spread. Infections were incubated at 34°C with 5% CO2 and 100% humidity for a duration that depended on the specific experiment:

#### Pharmacological inhibition of lipid metabolism

Enzyme inhibitors or the corresponding DMSO vehicle control were added at 4 hpi to minimize potential effects on viral entry. The inhibitors used were myriocin from *Mycelia sterilia* (50 µM; Sigma-Aldrich), D609 potassium salt (50 µM; Sigma-Aldrich), and eliglustat (10 µM; Sigma-Aldrich). Samples were collected at 22 and 46 hpi, with fresh medium containing the corresponding inhibitor or vehicle control supplied following media replacement.

#### Sphingomyelinase treatment

Infected cells were treated with *Staphylococcus aureus* sphingomyelinase (1 U/mL; Sigma-Aldrich) for 1 h at 22 hpi at 34°C. Following treatment, cells were washed once with OptiMEM, and the medium was replaced. Infection was then allowed to proceed for an additional 1 h before sample collection.

#### Lipid supplementation

Lipids were pooled and dried under a stream of argon. The resulting lipid film was heated to 70 °C and hydrated with PBS preheated to 70 °C to form multilamellar vesicles. The suspension was rapidly mixed to obtain a final lipid concentration of 320 µM in PBS containing 3% fatty-acid-free BSA, sonicated for 2 min in a bath sonicator (180W), and incubated for at least 1 h at 37 °C. Serially diluted lipid mixtures were added to infected cells at 22 hpi and incubated for 1 h to allow lipid incorporation into cellular membranes. Following medium replacement, viral output was collected 1 h after lipid delivery and quantified by flow virometry. Lipids used for supplementation (Avanti): Ceramide (d18:1/18:0), dihydroceramide (d18:0/18:0), phosphatidylglycerol (18:0/18:0), lyso-PC (16:0), and lyso-PG (18:1)

### Thin layer chromatography

#### Virus purification and lipid extraction

9 mL of virus-containing samples were derived from MOI = 6 IU/cell infections in 10 cm dishes collected at 32 hpi. Samples were clarified by centrifugation at 500 × g for 10 min. The clarified supernatant was subjected to centrifugation through a discontinuous 20%/60% sucrose cushion for 1 h at 100,000 × g at 4 °C. The interface was collected, diluted 1:1 with PBS, and centrifuged through a 30% sucrose cushion at 100,000 × g at 4 °C for 1 h to pellet the virus.

#### Lipid extraction

Lipids were extracted using a modified acidified Bligh–Dyer method adapted from Reis et al. (2013) (83). For cellular samples, cells were detached by trypsinization and collected by centrifugation. Viral pellets were resuspended in the residual liquid by vigorous vortexing, and the tubes were sonicated for 2 min. Samples were then mixed with 320 µL of ice-cold methanol (Sigma) and transferred to conical glass tubes (Kimble). 160 µL of ice-cold chloroform (Sigma) was added, and samples were vortexed and incubated with shaking for 1 h at room temperature. The extracts were maintained at −20 °C for at least one night before further processing. Next, 150 μL of HPLC-grade water (Fisher) was added to induce phase separation, and samples were vortexed and centrifuged at 2,000 × g for 5 min. The upper aqueous phase was retained for a second extraction, and the lower organic phase was collected in a separate glass tube (Kimble).

The retained aqueous phase was supplemented with 160 µL of chloroform and 6 µL of 1 M HCl, vortexed, and incubated with shaking for 1 h at room temperature. Following centrifugation at 2,000 × g for 5 min, the lower organic phase was collected and combined with the first organic extract. The combined organic extracts were air-dried overnight. Dried lipids were resuspended in 50 µL of chloroform/methanol (1:1, v/v), incubated with shaking for 1 h at room temperature, and stored at −20 °C for at least 24 h before analysis.

#### Thin-layer chromatography

Lipid extracts were separated on HPTLC silica gel 60 plates (Merck). Before sample application, plates were washed twice with chloroform/methanol/water (65:25:4, v/v/v) and dried at 80 °C for 15 min after each wash. Samples (5 µL per lane) were applied at 1 cm intervals along a baseline positioned 2 cm above the lower edge, leaving 1.5 cm margins at the sides of the plate. Phospholipids and sphingomyelin were separated using chloroform/methanol/water (65:25:4, v/v/v) for the first 5 cm. The plate was air-dried for approximately 20 min before proceeding with the separation of cholesterol and ceramides with two successive developments in chloroform/methanol/acetic acid (190:9:1, v/v/v) to the top of the plate. Following chromatography, plates were air-dried for 1 h, sprayed with 3% (w/v) cupric acetate (Sigma) in 8% (v/v) phosphoric acid (Sigma), and air-dried again for 20 min. Lipid bands were visualized by charring at 180 °C for 8 min. Plates were imaged in a Li-Cor Odyssey M imaging system. Band intensities were quantified by densitometry in ImageJ (Fiji), and lipid identities were assigned using internal standards (Avanti): Ceramide (d18:1/18:0), dihydroceramide (d18:0/18:0), sphingomyelin (d18:1/18:0), brain-derived SM, β-glucosylceramide (d18:1/16:0), cholesteryl ester (18:1), DAG (16:0/18:1), MAG (18:1), phosphatidylethanolamine (18:1/18:1), plasmalogen-PE (P-18:0/18:1), phosphatidylcholine (18:0/18:0), phosphatidylglycerol (18:0/18:0), phosphatidylinositol (18:0/18:0), phosphatidylserine (18:0/18:0), lyso-PC (16:0), lyso-PG (18:1), lyso-PE (18:1).

### Lipidomics

LC–MS-grade solvents were used for all LC–MS procedures. All tubes used for sample handling and purification were pretreated with HNE20 containing 0.1% BSA to minimize virus loss through adsorption to plastic surfaces.

#### Infections

MDCK-SIAT1, A549, or Calu-3 cells were grown to confluence in 6-well plates at 37 °C, 5% CO₂, and 100% humidity. Cells were washed twice with HBSS (Thermo Fisher), and 175 µL of the corresponding virus diluted in OptiMEM (Thermo Fisher) was added at an MOI of 6 IU/cell. Cells were incubated at room temperature for 1 h with frequent shaking to allow virion attachment. Following attachment, cells were washed twice with HBSS, and 1.5 mL of OptiMEM was added per well. Infected cells were incubated at 34 °C with 5% CO₂ and 100% humidity, and the medium was replaced at 4 hpi. Samples were collected at either 12 or 32 hpi, depending on the experiment. For samples collected at 32 hpi, the medium was also replaced at 20 hpi. Experiments using Calu-3 cells included the addition of 20 mM NH₄Cl at 4 hpi to prevent secondary infection, and the medium was replaced at 12 hpi but not at 20 hpi. Supernatants were clarified for 10 min at 500 x g, transferred to low-binding 2 ml tubes (Sigma), and stored at -80 °C until further processing.

#### Virus Sample purification for lipidomic analysis

Virus-containing supernatants were purified by centrifugation through a 20%/60% sucrose cushion in HNE20 using an SW60 rotor at 100,000 × g for 1 h at 4 °C. Samples were verified to contain at least 10^8^ total virions. Purified samples were then transferred to 1.5 mL low-binding tubes (Sarstedt), mixed with ice-cold methanol at a 1:1 ratio (v/v) and stored at −80 °C.

#### Cell sample preparation for lipidomic analysis

Cells were washed twice on ice with 0.5 mL NaCl 154 mM, then incubated on ice in 0.4 mL LC/MS methanol for 5 minutes. 0.4 mL of LC/MS water was then added to each well, and cells were scraped using cell scrapers. Samples were then transferred to 1.5 mL low-binding tubes (Sarstedt) and stored at -80 °C until further processing

#### Sample Extraction for Lipidomics

All samples were processed via a modified Bligh-Dyer two-phase extraction. To each sample, an equal volume of chloroform was added. Samples were shaken for 30 minutes under refrigeration and centrifuged at 16,000 x g for 20 min. The bottom (organic) layer was collected for lipidomic analysis. The sample was dried down under vacuum and resuspended in an equivalent volume of 5 µg/mL butylated hydroxytoluene in 6:1 isopropanol/methanol for targeted bulk lipidomics.

#### Lipidomic mass spectrometry

Broad targeted lipidomics was performed on a LD40 X3 UHPLC (Shimadzu Co.) and a 7500 QTrap mass spectrometer (AB Sciex Pte. Ltd.) for separation and detection. Lipids were separated by lipid class on a Water XBridge Amide column (3.5 μm, 3 mm X 100 mm) using a 9-minute binary gradient from 100 % 5 mM ammonium acetate, 5 % water in acetonitrile apparent pH 8.4 to 95% 5 mM ammonium acetate, 50 % water in acetonitrile apparent pH 8.0. All lipids were detected using scheduled MRMs that leveraged fatty acid product ions, headgroup or invariant chain product ions, or neutral loss ion combinations that were conserved within each lipid class. SPLASH™ LIPIDOMIX™ Mass Spec Standard (Avanti Research) was added to sample QCs.

#### Lipidomic data processing and normalization

All signals were integrated using SciexOS 3.1 (AB Sciex Pte. Ltd.). Signals with greater than 50% missing values for a specific dataset were discarded and remaining missing values were replaced with the 1/5th the lowest registered signal value.

An absolute signal intensity cut-off filter of 10,000–30,000 counts was applied on a batch-specific basis to remove high-variance or baseline noise signals. The cut-off filter threshold for each batch was estimated at three times the estimated baseline or blank signal across all lipid signals, and signals below this threshold were excluded from subsequent analyses.

Data were total signal normalized (TSN) before analysis. For ease of interpretation, TSN values were then multiplied by the average sample sum to retain the instrument’s detector counts scale.

#### Lipidomic data analysis and exclusion criteria

Given the relatively low lipid abundance in viral samples, sample quality was assessed to identify samples with aberrant lipid abundance profiles. Total-signal-normalized data were evaluated independently for each dataset. Three complementary approaches were used: principal component analysis, total lipid signal distribution across lipid classes, and hybrid hierarchical K-means clustering with scaled lipidomic data comparisons. Hybrid hierarchical k-means clustering was performed using the hkmeans function from the R package *factoextra*. For this approach, lipidomic data were log-transformed and standardized by scaling each lipid variable to unit variance. We then used hierarchical clustering with Ward’s minimum variance method based on a similarity measure of Euclidean distance applied to normalized data. Cluster assignments were visualized using dendrograms, heatmaps, and cluster plots. Samples displaying markedly /aberrant lipidomic profiles relative to their corresponding experimental groups were considered outliers and excluded from subsequent analyses to minimize the influence of extreme variability in statistical analysis. The excluded samples are indicated in the corresponding figure legends.

#### Multivariate linear regression analysis

Before analysis, lipidomic data were normalized by log-transformation. The multivariate regression analysis was performed in R (V 4.5.3) using the lm function from “stats” package. Unless they were the variable in question, the model included as covariates the timepoint and virus strain. 95% confidence intervals were calculated using the “confint” function from “stats” package in R. Information retrieved from the model was re-transformed to the original units. The effect size is the slope (estimate) of the model and fold-changes were calculated as (intercept + estimate)/intercept. A Benjamini-Hochberg procedure was implemented to adjust p-values for multiple hypothesis testing.

#### PCA

Principal component analysis was performed using the prcomp function from the R package stats. Variables were centered and scaled to unit variance prior to analysis. PCA results were visualized using the factoextra package, with samples colored according to their experimental group and 95% confidence ellipses used to illustrate group distributions.

#### Radar plots

Lipid-class abundance profiles were visualized using radar plots generated with the R package fmsb. Mean standardized lipid-class abundance values (Z-scores) were calculated across the complete dataset.

#### Fold-changes and T-tests

Individual lipid species or summed lipid-class abundances were log10-transformed prior to statistical analysis. Differences between conditions were evaluated using unpaired, two-sided Welch’s t-tests. Fold changes (FC) were calculated by back-transforming the differences in mean log10 abundance between conditions. P-values were adjusted for multiple comparisons using the Benjamini–Hochberg false discovery rate procedure. Adjusted p-values (q-values) below 0.05 were considered statistically significant. Results were visualized using heatmaps displaying log2-transformed fold changes (log2FC) between the indicated conditions. Only lipid classes exhibiting statistically significant differences (q < 0.05) were represented by their corresponding log2FC values

#### Lipid Set Enrichment Analysis

A linear model was fitted to the log-transformed abundance of individual lipid species using the limma package in R. Paired sample identifier and timepoint were included as explanatory variables to assess changes in lipid abundance between 12 and 20-32 hpi. Empirical Bayes moderation was applied to the fitted model to improve variance estimation across lipid species. Moderated t-statistics for the 20-32 hpi versus 12 hpi comparison were extracted and used to rank lipid species according to the magnitude and direction of their temporal changes in abundance. Pre-ranked enrichment analysis was subsequently performed using the fgsea package, with 10,000 permutations. Two predefined lipid sets, with filament-associated and sphere-associated lipid species (Fig. 2 and S3) were evaluated independently. Only lipid species present in both the ranked dataset and the corresponding predefined lipid sets were included.

### Other statistics

Boxplots show a horizontal line indicating the median and lower and upper hinges corresponding to the first and third quartiles. The lower and upper whiskers extend to 1.5x IQR (interquartile range) from the respective hinge. Determination of statistical significance included Wilcoxon Rank-Sum test, and Welch’s t-test. The test used in each case is indicated for the corresponding panels in the figure captions and the statistical significance is shown as: ns (non-significant), ∗p ≤ 0.05, ∗∗p ≤ 0.01, ∗∗∗p ≤ 0.001, ∗∗∗∗p ≤ 0.0001.

## ACKNOWLEDGEMENTS

We thank Robert V. Stahelin for sharing reagents and providing valuable insights, Joshua Zimmerberg and Richard Pastor for helpful discussions, and Eric Bohrnsen for assistance with lipidomic data acquisition and method establishment. This research was supported by the Intramural Research Program of the National Institutes of Health (NIH), projects ZIA AI001385 and ZIA AI001423. The contributions of the NIH authors are considered Works of the United States Government. The findings and conclusions presented in this paper are those of the authors and do not necessarily reflect the view of the NIH or the U.S. Department of Health and Human Services. The funders had no role in study design, data collection and analysis, decision to publish, or preparation of the manuscript.

## AUTHOR CONTRIBUTIONS

Conceptualization: ASP, BM, CJD, and TI. Methodology: ASP, BM, NTB, EP, TL, BS, and TI. Investigation: ASP, BM, CJD, TI. Formal analysis: ASP, NTB, and BS. Resources: NB, EP, TI. Writing – original draft: ASP. Writing -editing and reviewing: ASP, BM, BS, and TI. Supervision: TI. Funding acquisition: TI.

