## Supplementary material for "Specific lipid changes control virion shape during influenza A virus infection": Figure S1

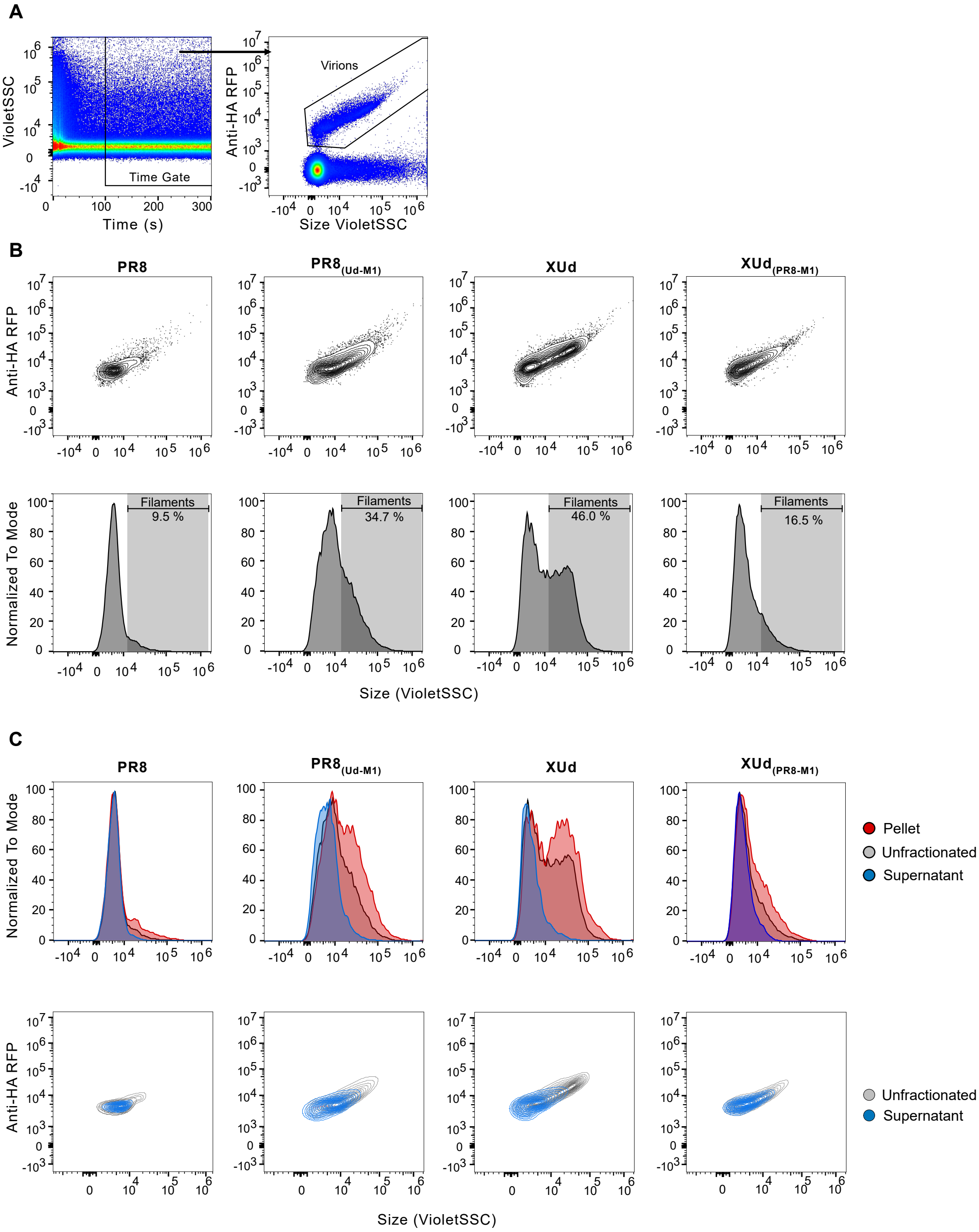

A
VioletSSC
$10^6$ $10^5$ $10^4$ 0 $-10^4$
Time Gate
0 100 200 300
Time (s)
Anti-HA RFP
$10^7$ $10^6$ $10^5$ $10^4$ $10^3$ 0 $-10^3$
Virions
$-10^4$ 0 $10^4$ $10^5$ $10^6$
Size VioletSSC
B
PR8
$PR8_{(Ud-M1)}$
XUd
$XUd_{(PR8-M1)}$
Anti-HA RFP
$10^7$ $10^6$ $10^5$ $10^4$ $10^3$ 0 $-10^3$
$-10^4$ 0 $10^4$ $10^5$ $10^6$
Normalized To Mode
100 80 60 40 20 0
Filaments 9.5 %
Filaments 34.7 %
Filaments 46.0 %
Filaments 16.5 %
$-10^4$ 0 $10^4$ $10^5$ $10^6$
Size (VioletSSC)
C
PR8
$PR8_{(Ud-M1)}$
XUd
$XUd_{(PR8-M1)}$
Normalized To Mode
100 80 60 40 20 0
$-10^4$ 0 $10^4$ $10^5$ $10^6$
Pellet
Unfractionated
Supernatant
Anti-HA RFP
$10^7$ $10^6$ $10^5$ $10^4$ $10^3$ 0 $-10^3$
0 $10^4$ $10^5$ $10^6$
Unfractionated
Supernatant
Size (VioletSSC)

**Supplementary figure 1. Relating to Figure 1. Flow virometry gating strategy and particle shape quantification**

A) Flow virometry gating strategy used to identify virions. Virus particles were detected by HA staining with an anti-HA antibody, while violet side scatter (VioletSSC) was used as a proxy for particle size.

B) Representative example of the flow virometry-based quantification of filamentous virions.

C) Representative outcome of virion shape enrichment by low-speed centrifugation.
