## Supplementary material for "Specific lipid changes control virion shape during influenza A virus infection": Figure S2

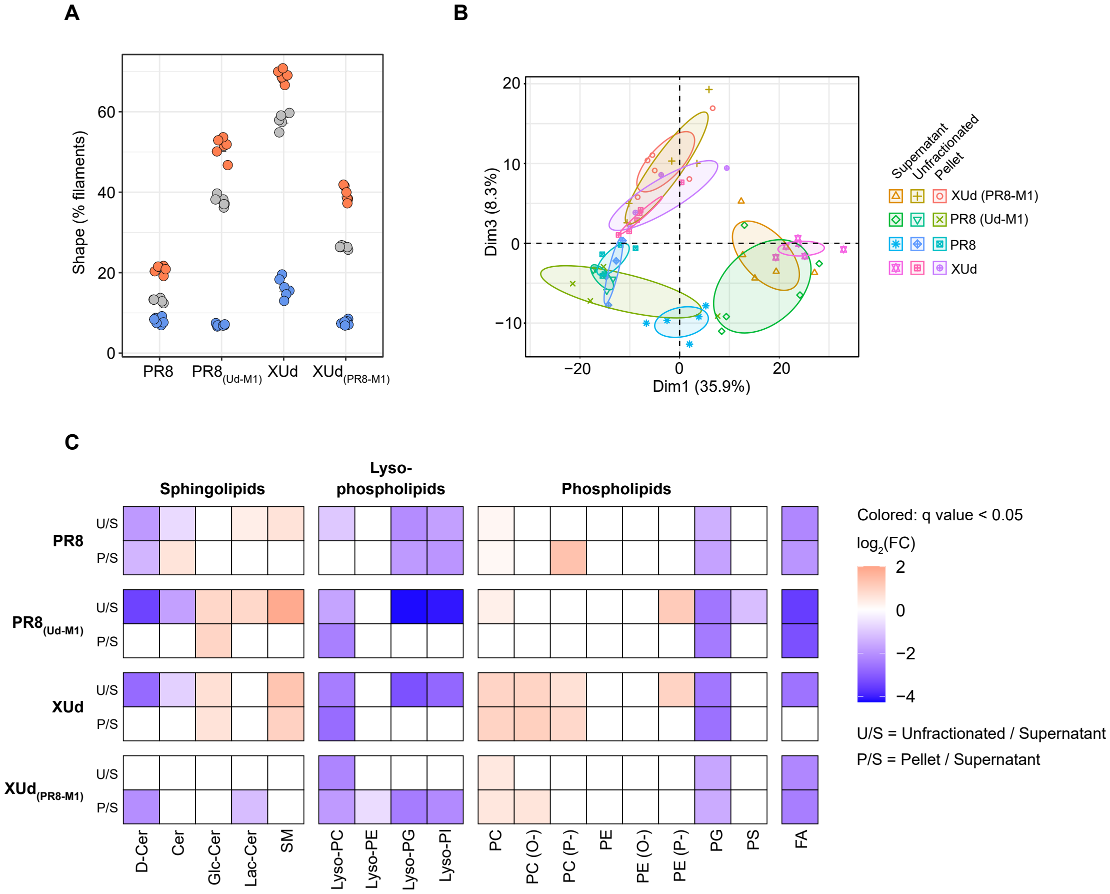

A
Shape (% filaments)
0
20
40
60
PR8
PR8$_{(Ud-M1)}$
XUd
XUd$_{(PR8-M1)}$
B
Dim3 (8.3%)
20
10
0
−10
−20
0
20
Dim1 (35.9%)
Supernatant
Unfractionated
Pellet
XUd (PR8-M1)
PR8 (Ud-M1)
PR8
XUd
C
Sphingolipids
Lyso-phospholipids
Phospholipids
PR8
U/S
P/S
PR8$_{(Ud-M1)}$
U/S
P/S
XUd
U/S
P/S
XUd$_{(PR8-M1)}$
U/S
P/S
D-Cer
Cer
Glc-Cer
Lac-Cer
SM
Lyso-PC
Lyso-PE
Lyso-PG
Lyso-PI
PC
PC (O-)
PC (P-)
PE
PE (O-)
PE (P-)
PG
PS
FA
Colored: q value < 0.05
$log_2$(FC)
2
0
−2
−4
U/S = Unfractionated / Supernatant
P/S = Pellet / Supernatant

**Supplementary figure 2. Relating to Figure 1. Lipid composition varies within IAV populations according to virion shape in A549-produced virions.**

A) Percentage of filamentous virions measured by flow virometry in the unfractionated sample (grey) and the corresponding sphere-enriched supernatant (blue) and filament-enriched pellet (orange) fractions for PR8, XUd, $XUd_{(PR8\text{-}M1)}$, and $PR8_{(Ud\text{-}M1)}$ produced in A549 cells.

B) PCA of 578 individual virion lipid species across strains.

C) Heatmap comparing lipid class abundance between the unfractionated and supernatant (U/S) and pellet and supernatant (P/S) samples for each virus strain. Values are log2 FC. Colored cells indicate significant differences after FDR correction ($q < 0.05$).

Six replicate samples were generated per strain–fraction combination. Eight samples did not yield usable measurements due to unusually low signal intensities and high proportion of mission values: PR8 unfractionated ($n = 1$), PR8 supernatant ($n = 1$), PR8 pellet ($n = 1$), XUd pellet ($n = 2$), XUd (PR8-M1) unfractionated ($n = 1$), PR8 (Ud-M1) supernatant ($n = 1$) and PR8 (Ud-M1) pellet ($n = 1$). Samples excluded before lipidomic analysis (Methods) were: PR8 unfractionated ($n = 1$), $PR8_{(Ud\text{-}M1)}$ pellet ($n = 1$), $PR8_{(Ud\text{-}M1)}$ unfractionated ($n = 2$), and $XUd_{(PR8\text{-}M1)}$ supernatant ($n = 1$). In C), independent unpaired Welch’s t-tests were performed. FDR correction was applied separately within each virus dataset.
