## Supplementary material for "Specific lipid changes control virion shape during influenza A virus infection": Figure S3

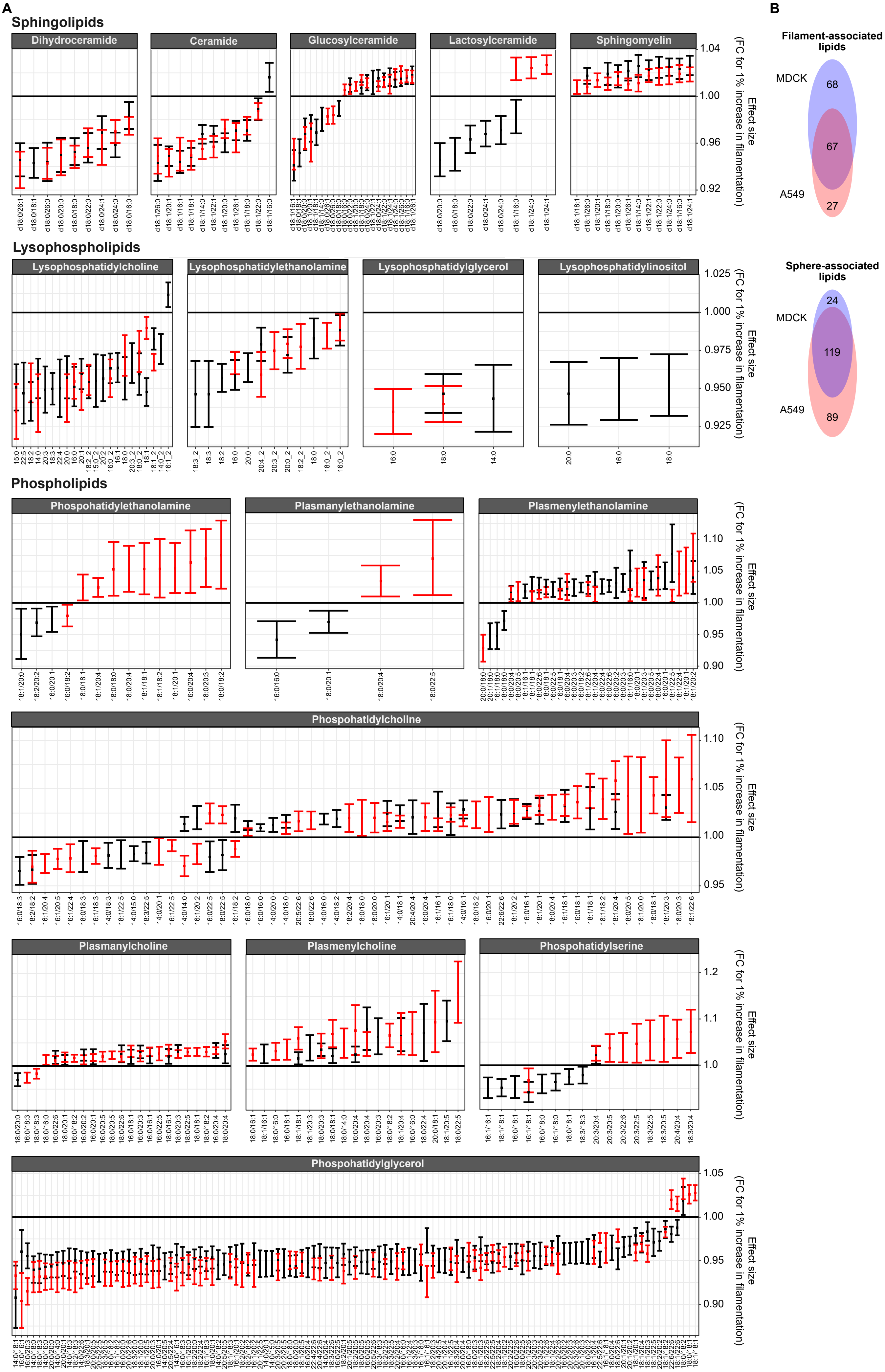

A
Sphingolipids
Effect size (FC for 1% increase in filamentation)
1.04 1.00 0.96 0.92
Dihydroceramide
d18:0/26:1 d18:0/18:1 d18:0/26:0 d18:0/20:0 d18:0/18:0 d18:0/22:0 d18:0/24:1 d18:0/24:0 d18:0/16:0
Ceramide
d18:1/26:0 d18:1/20:1 d18:1/16:1 d18:1/18:1 d18:1/14:0 d18:1/22:1 d18:1/20:0 d18:1/26:1 d18:1/18:0 d18:1/22:0 d18:1/16:0
Glucosylceramide
d18:1/16:1 d18:0/18:1 d18:0/20:0 d18:1/20:1 d18:1/18:1 d18:1/14:0 d18:0/26:1 d18:0/26:0 d18:0/18:0 d18:0/16:0 d18:0/22:0 d18:1/20:0 d18:1/18:0 d18:0/24:0 d18:1/22:1 d18:0/24:1 d18:1/22:0 d18:1/24:1 d18:1/24:0 d18:1/26:0 d18:1/16:0 d18:1/26:1
Lactosylceramide
d18:0/20:0 d18:0/18:0 d18:0/22:0 d18:0/24:1 d18:0/24:0 d18:1/16:0 d18:1/24:0 d18:1/24:1
Sphingomyelin
d18:1/18:1 d18:1/26:0 d18:1/20:1 d18:1/18:0 d18:1/20:0 d18:1/26:1 d18:1/14:0 d18:1/22:1 d18:1/22:0 d18:1/24:0 d18:1/16:0 d18:1/24:1
Lysophospholipids
Effect size (FC for 1% increase in filamentation)
1.025 1.000 0.975 0.950 0.925
Lysophosphatidylcholine
15:0 22:5 18:2 14:0 20:3 18:3 22:4 20:0 16:0 20:1 18:2_2 15:0_2 20:2 16:0_2 16:1 18:0 20:3_2 18:0_2 18:1 18:1_2 14:0_2 16:1_2
Lysophosphatidylethanolamine
18:3_2 18:3 18:2 16:0 20:0 20:4_2 20:3_2 20:0_2 18:2_2 18:0 18:0_2 16:0_2
Lysophosphatidylglycerol
16:0 18:0 14:0
Lysophosphatidylinositol
20:0 16:0 18:0
Phospholipids
Effect size (FC for 1% increase in filamentation)
1.10 1.05 1.00 0.95 0.90
Phospohatidylethanolamine
18:1/20:0 18:2/20:2 16:0/20:1 16:0/18:2 18:0/18:1 18:1/20:4 18:0/18:0 18:0/20:4 18:1/18:1 18:1/18:2 18:1/20:1 16:0/20:4 18:0/20:3 18:0/18:2
Plasmanylethanolamine
16:0/16:0 18:0/20:1 18:0/20:4 18:0/22:5
Plasmenylethanolamine
20:0/18:0 20:1/18:0 16:1/18:0 18:0/18:0 18:0/20:4 18:0/20:5 18:1/16:1 18:1/18:1 18:0/22:6 18:0/18:1 16:0/22:5 16:0/18:1 16:0/20:4 16:0/20:3 16:0/18:2 18:1/22:6 18:1/20:4 16:0/22:4 16:0/22:6 16:0/20:2 18:0/20:3 18:1/16:0 18:0/20:1 18:1/20:3 16:0/20:5 18:0/22:4 16:0/20:1 18:1/22:5 18:1/22:4 18:1/20:1 18:1/20:2
Phospohatidylcholine
Effect size (FC for 1% increase in filamentation)
1.10 1.05 1.00 0.95
16:0/18:3 18:2/18:2 16:1/20:4 16:1/20:5 16:1/22:4 18:0/18:3 16:1/18:3 14:0/18:3 18:1/22:5 14:0/15:0 18:3/22:5 14:0/20:1 16:1/22:5 14:0/14:0 16:1/20:2 16:0/22:5 18:0/22:5 16:1/18:2 16:0/18:0 16:0/16:0 14:0/20:0 14:0/18:0 20:5/22:6 18:0/22:6 14:0/16:0 14:0/18:2 18:2/20:4 18:0/18:0 18:0/20:0 16:1/20:1 14:0/18:1 20:4/20:4 16:0/20:4 16:1/16:1 16:1/18:0 14:0/16:1 18:0/18:2 16:0/20:1 22:6/22:6 18:1/20:2 16:0/16:1 18:1/20:1 18:0/20:4 16:1/18:1 16:0/18:1 18:1/18:1 18:1/18:2 18:1/20:4 18:0/20:5 18:1/20:0 18:0/18:1 18:1/20:3 18:0/20:3 18:1/22:6
Effect size (FC for 1% increase in filamentation)
1.2 1.1 1.0
Plasmanylcholine
18:0/20:0 16:0/18:3 18:0/18:3 18:0/16:0 16:0/22:6 18:0/20:1 16:0/18:2 16:0/20:2 16:0/20:1 16:0/20:5 18:0/20:5 18:0/22:6 16:0/18:1 16:0/20:3 16:0/16:1 16:0/22:5 18:0/16:1 18:0/20:3 18:0/22:5 18:0/18:1 18:0/18:2 16:0/20:4 18:0/20:4
Plasmenylcholine
18:0/16:1 18:1/16:1 18:0/16:0 16:0/18:1 18:1/18:1 18:1/20:3 18:0/20:3 18:0/18:1 18:0/14:0 16:0/20:4 18:0/20:4 16:0/20:3 18:0/18:2 18:1/20:4 16:0/16:0 18:0/22:4 20:0/18:1 18:1/20:5 18:0/22:5
Phospohatidylserine
16:1/16:1 18:1/18:1 18:0/18:1 16:1/18:1 16:0/18:0 16:1/18:0 18:0/18:1 18:3/18:3 20:3/20:4 20:3/20:5 20:3/22:6 20:3/22:5 18:3/22:5 18:3/20:5 20:4/20:4 18:3/20:4
Phospohatidylglycerol
Effect size (FC for 1% increase in filamentation)
1.05 1.00 0.95 0.90
14:0/18:1 16:0/16:1 16:0/20:3 14:0/18:0 18:0/18:3 14:0/16:0 20:0/20:0 14:0/14:0 20:0/20:1 14:0/18:3 18:2/18:3 14:0/22:6 18:3/20:1 20:0/20:5 20:5/22:5 18:3/20:5 16:0/18:2 16:1/18:2 16:0/20:0 20:0/22:6 18:3/20:0 18:1/20:0 16:1/20:5 20:0/20:3 16:0/20:1 14:0/20:5 20:5/22:4 14:0/16:1 16:0/18:3 16:1/20:0 18:2/20:0 18:2/22:4 16:1/18:3 18:0/20:1 14:0/18:2 20:5/20:5 18:1/18:3 16:1/20:1 18:2/20:2 18:2/18:2 16:1/20:2 20:1/22:5 14:0/20:1 14:0/15:0 20:3/20:5 20:2/20:5 18:0/18:0 18:0/20:0 18:1/20:5 16:0/20:4 22:4/22:6 20:4/22:6 14:0/20:4 18:3/22:6 16:0/22:5 18:2/20:1 20:1/20:5 18:2/20:5 18:0/20:5 16:0/20:5 20:5/22:6 18:3/18:3 18:2/22:5 18:3/22:5 20:2/20:4 16:0/16:0 16:1/22:4 18:3/20:3 16:1/18:0 16:1/16:1 18:2/20:3 20:4/20:5 20:1/20:4 16:1/22:5 18:3/20:4 20:0/20:4 16:0/18:0 18:0/20:3 16:1/20:3 18:2/22:6 22:5/22:5 18:2/20:4 18:1/20:2 20:2/22:5 16:0/22:6 18:0/22:5 20:1/22:6 20:3/20:3 20:3/22:5 16:1/22:6 18:1/22:4 20:2/22:6 16:0/20:2 20:2/20:3 20:3/22:6 20:1/20:3 18:0/20:2 16:1/20:4 22:5/22:6 16:1/18:1 18:0/20:4 18:0/22:6 20:1/20:1 20:1/20:2 18:1/20:1 18:1/20:4 18:1/20:3 18:1/22:5 20:2/20:2 18:1/18:2 22:6/22:6 18:1/22:6 18:0/18:2 18:0/18:1 18:1/18:1
B
Filament-associated lipids
MDCK
68
67
A549
27
Sphere-associated lipids
24
MDCK
119
A549
89

**Supplementary figure 3. Relating to Figure 2. Association of virion lipids with shape**

A) Overlay of multivariate regression evaluating the association between virion morphology and lipid composition in samples derived from A549 (black) and MDCK (red) cells. Only significant associations after multiple-testing correction are shown. Effect sizes represent the estimated fold change in lipid class abundance per one-percentage-point increase in the proportion of filamentous particles. Lines indicate the 95% confidence intervals.

B) Venn diagrams depicting the overlap between MDCK- and A549-derived virions in lipid species significantly associated with filaments ($n = 67$, upper) or spheres ($n = 119$, lower).
