## Supplementary material for "Specific lipid changes control virion shape during influenza A virus infection": Figure S4

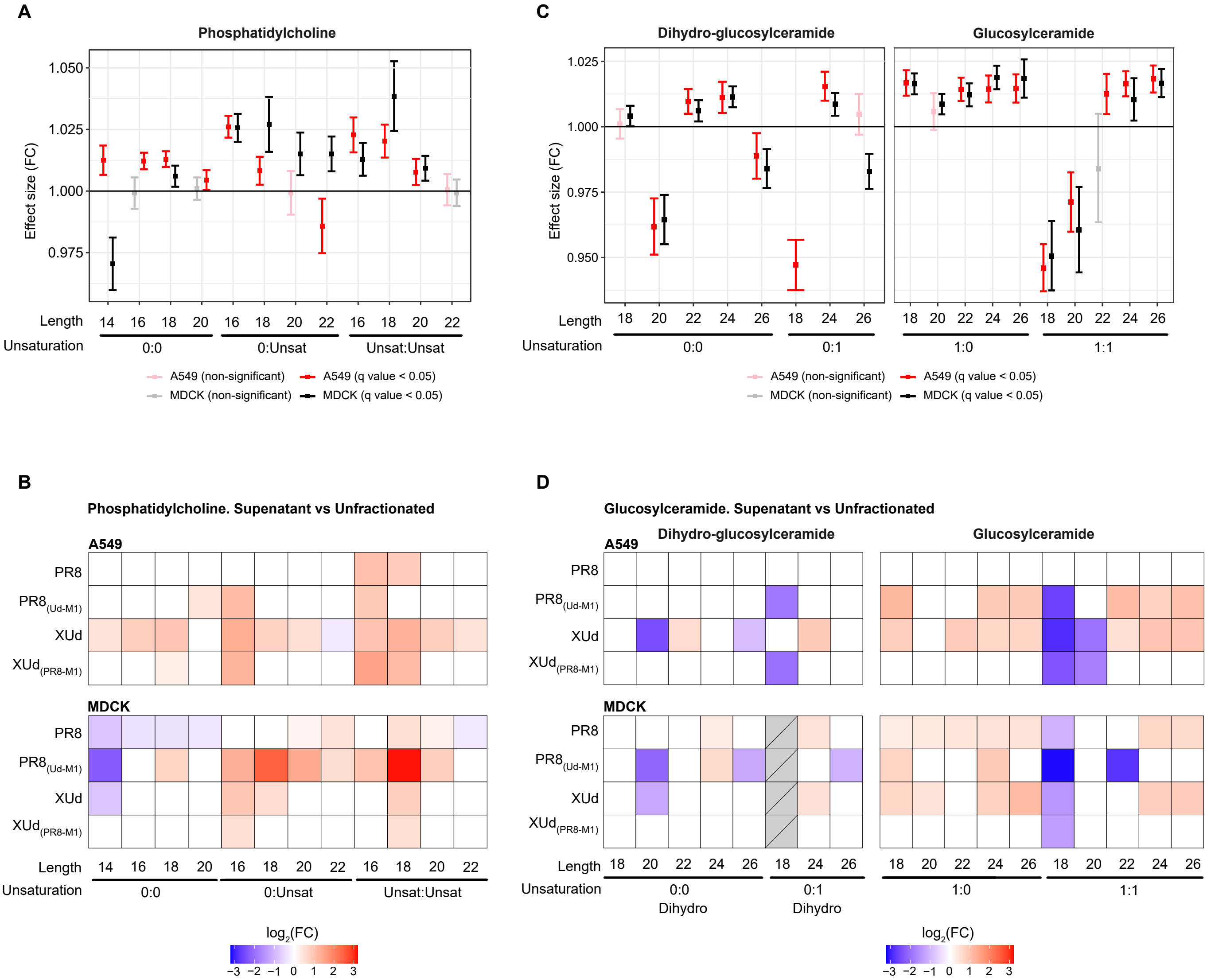

A
Phosphatidylcholine
Effect size (FC)
1.050
1.025
1.000
0.975
Length 14 16 18 20 16 18 20 22 16 18 20 22
Unsaturation 0:0 0:Unsat Unsat:Unsat
A549 (non-significant)
A549 (q value < 0.05)
MDCK (non-significant)
MDCK (q value < 0.05)
B
Phosphatidylcholine. Supenatant vs Unfractionated
A549
PR8
$PR8_{(Ud-M1)}$
XUd
$XUd_{(PR8-M1)}$
MDCK
PR8
$PR8_{(Ud-M1)}$
XUd
$XUd_{(PR8-M1)}$
Length 14 16 18 20 16 18 20 22 16 18 20 22
Unsaturation 0:0 0:Unsat Unsat:Unsat
$log_2$(FC)
−3 −2 −1 0 1 2 3
C
Dihydro-glucosylceramide
Glucosylceramide
Effect size (FC)
1.025
1.000
0.975
0.950
Length 18 20 22 24 26 18 24 26 18 20 22 24 26 18 20 22 24 26
Unsaturation 0:0 0:1 1:0 1:1
A549 (non-significant)
A549 (q value < 0.05)
MDCK (non-significant)
MDCK (q value < 0.05)
D
Glucosylceramide. Supenatant vs Unfractionated
Dihydro-glucosylceramide
Glucosylceramide
A549
PR8
$PR8_{(Ud-M1)}$
XUd
$XUd_{(PR8-M1)}$
MDCK
PR8
$PR8_{(Ud-M1)}$
XUd
$XUd_{(PR8-M1)}$
Length 18 20 22 24 26 18 24 26 18 20 22 24 26 18 20 22 24 26
Unsaturation 0:0 Dihydro 0:1 Dihydro 1:0 1:1
$log_2$(FC)
−3 −2 −1 0 1 2 3

**Supplementary Figure 4. Related to Figure 2. Relationships between PC and glucosylceramide physicochemical properties and virion shape.**

A) Multivariate linear regression analysis of the association between PC species abundance and virion shape.

B) Differences in PC species abundance between the unfractionated and sphere-enriched supernatant fractions.

C) Multivariate linear regression analysis of the association between dihydro-glucosylceramide and glucosylceramide species abundance and virion shape.

D) Differences in dihydro-glucosylceramide and glucosylceramide species abundance between the unfractionated and sphere-enriched supernatant fractions.

PC species are grouped according to their degree of unsaturation and the length of the longest acyl chain (sn-1 or sn-2). Dihydro-glucosylceramide and glucosylceramide species are grouped according to whether they contain sphinganine or sphingosine, respectively, and by acyl chain length and degree of unsaturation. In **A** and **C**, effect sizes represent the estimated fold change in lipid class abundance per one-percentage-point increase in the proportion of filamentous particles. Lines indicate the 95% confidence intervals. In **B** and **D**, values are expressed as log2 fold changes (FC; unfractionated/supernatant). Colored cells indicate statistically significant differences (Unpaired Welch’s *t*-tests, FDR-adjusted $q < 0.05$).
