## Supplementary material for "Specific lipid changes control virion shape during influenza A virus infection": Figure S5

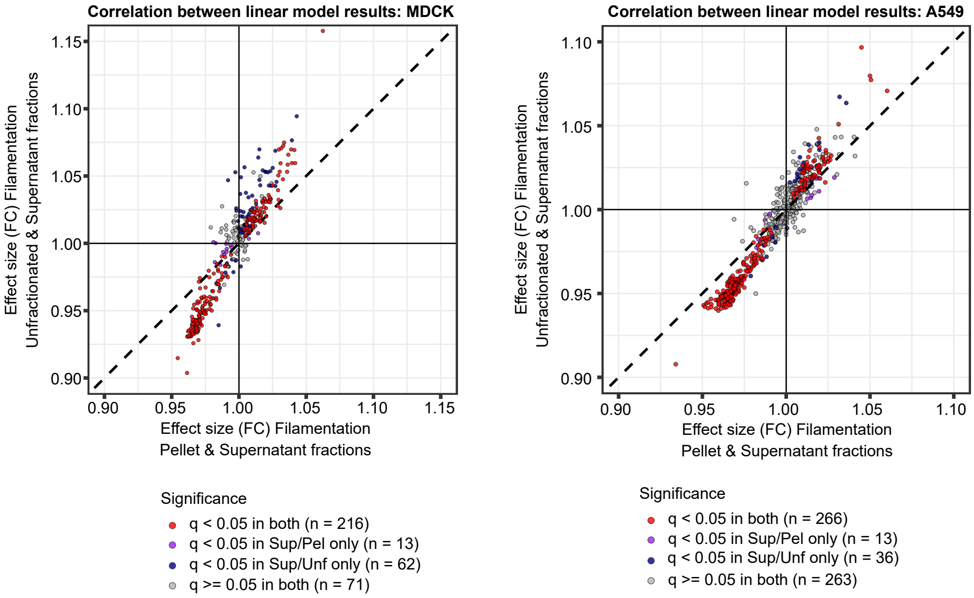

Correlation between linear model results: MDCK
Effect size (FC) Filamentation
Unfractionated & Supernatant fractions
1.15
1.10
1.05
1.00
0.95
0.90
0.90
0.95
1.00
1.05
1.10
1.15
Effect size (FC) Filamentation
Pellet & Supernatant fractions
Significance
q < 0.05 in both (n = 216)
q < 0.05 in Sup/Pel only (n = 13)
q < 0.05 in Sup/Unf only (n = 62)
q >= 0.05 in both (n = 71)
Correlation between linear model results: A549
Effect size (FC) Filamentation
Unfractionated & Supernatnat fractions
1.10
1.05
1.00
0.95
0.90
0.90
0.95
1.00
1.05
1.10
Effect size (FC) Filamentation
Pellet & Supernatant fractions
Significance
q < 0.05 in both (n = 266)
q < 0.05 in Sup/Pel only (n = 13)
q < 0.05 in Sup/Unf only (n = 36)
q >= 0.05 in both (n = 263)

**Supplementary figure 5. Relating to Figure 2. Pellet vs Unfractionated dataset regression analysis**

Comparison of multivariate regression results correlating individual lipid species abundance to the proportion of filamentous particles in two datasets comprising either the supernatant and unfractionated samples or the supernatant and pellet fractions, shown for samples generated in MDCK cells (left) and A549 cells (right). Virus strain was included as a covariate in the regression models. Effect sizes represent the estimated fold change in lipid class abundance per one-percentage-point increase in the proportion of filamentous particles. The dashed line indicates the line of identity ($y = x$). Points are colored red, blue/purple, or gray to indicate statistical significance after FDR correction in both datasets, only one dataset, or neither dataset, respectively.
