## Supplementary material for "Specific lipid changes control virion shape during influenza A virus infection": Figure S6

**A**

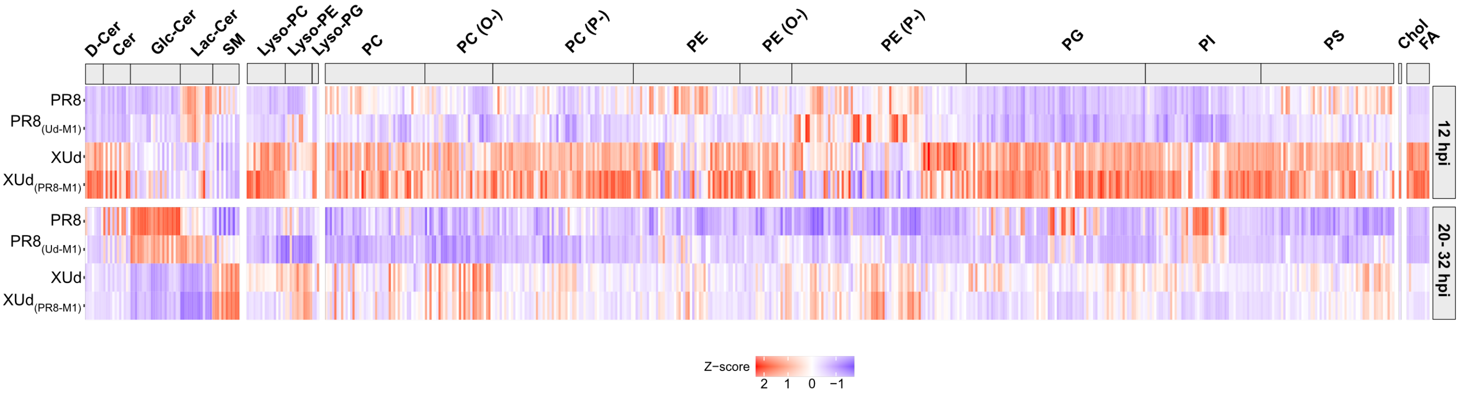

D-Cer
Cer
Glc-Cer
Lac-Cer
SM
Lyso-PC
Lyso-PE
Lyso-PG
PC
PC (O-)
PC (P-)
PE
PE (O-)
PE (P-)
PG
PI
PS
Chol
FA
PR8
$PR8_{(Ud-M1)}$
XUd
$XUd_{(PR8-M1)}$
12 hpi
PR8
$PR8_{(Ud-M1)}$
XUd
$XUd_{(PR8-M1)}$
20- 32 hpi
Z−score
2 1 0 −1


**B**

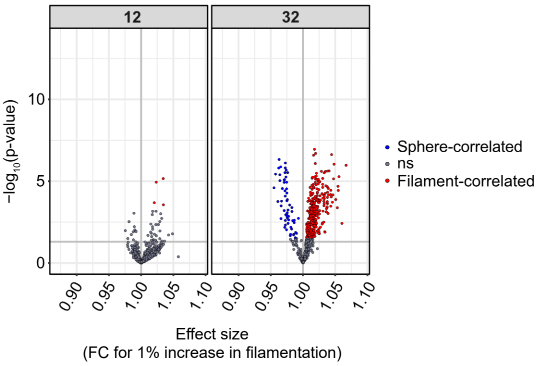

12
32
$-log_{10}$(p-value)
10
5
0
0.90 0.95 1.00 1.05 1.10
0.90 0.95 1.00 1.05 1.10
Effect size
(FC for 1% increase in filamentation)
Sphere-correlated
ns
Filament-correlated

**Supplementary figure 6. Relating to Figure 3. Virus strain determines virion lipid composition**

A) Heatmap displaying the relative abundance of individual lipid species across virus strains and timepoints. Abundances were standardized across the complete dataset and are displayed as Z-scores.

B) Effect sizes and statistical significance of associations between lipid abundance and percentage of filamentous virions, based on linear regression analyses of samples collected at 12 hpi and 20–32 hpi. Effect sizes represent the estimated fold change in lipid class abundance per one-percentage-point increase in the proportion of filamentous particles. Only associations with $q < 0.05$ are colored.
