## Supplementary material for "Specific lipid changes control virion shape during influenza A virus infection": Figure S7

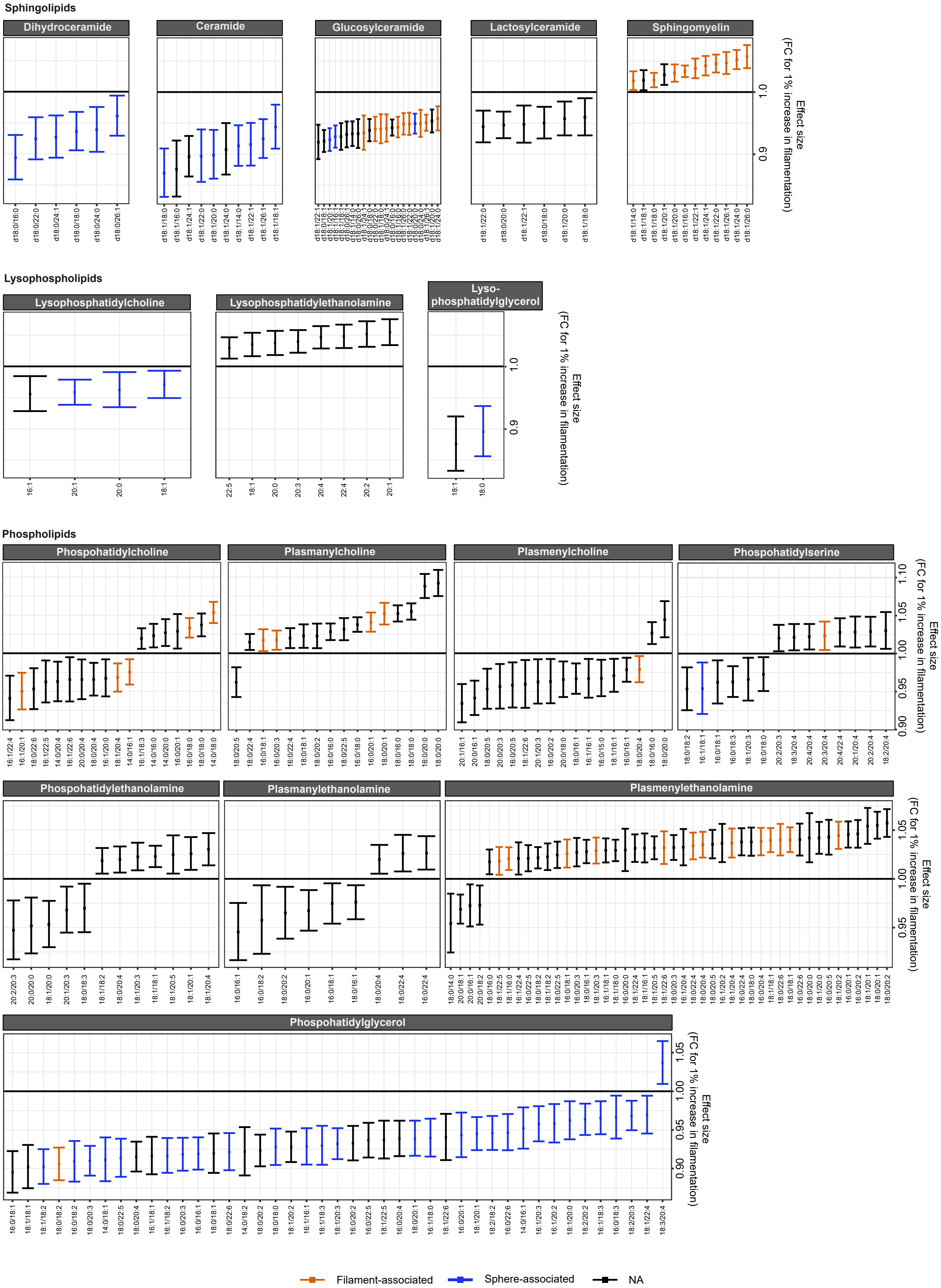

Sphingolipids
Dihydroceramide
d18:0/16:0 d18:0/22:0 d18:0/24:1 d18:0/18:0 d18:0/24:0 d18:0/26:1
Ceramide
d18:1/18:0 d18:1/16:0 d18:1/24:1 d18:1/22:0 d18:1/20:0 d18:1/24:0 d18:1/14:0 d18:1/22:1 d18:1/26:1 d18:1/18:1
Glucosylceramide
d18:1/22:1 d18:0/18:1 d18:1/20:1 d18:1/16:1 d18:1/18:1 d18:0/26:1 d18:1/14:0 d18:0/26:0 d18:1/24:1 d18:0/18:0 d18:0/22:0 d18:1/18:0 d18:0/24:1 d18:0/16:0 d18:1/16:0 d18:1/26:0 d18:1/22:0 d18:0/20:0 d18:0/24:0 d18:1/26:1 d18:1/20:0 d18:1/24:0
Lactosylceramide
d18:1/22:0 d18:0/20:0 d18:1/22:1 d18:0/18:0 d18:1/20:0 d18:1/18:0
Sphingomyelin
d18:1/14:0 d18:1/18:1 d18:1/18:0 d18:1/20:1 d18:1/20:0 d18:1/16:0 d18:1/22:1 d18:1/24:1 d18:1/22:0 d18:1/26:1 d18:1/24:0 d18:1/26:0
1.0 0.9
Effect size
(FC for 1% increase in filamentation)
Lysophospholipids
Lysophosphatidylcholine
16:1 20:1 20:0 18:1
Lysophosphatidylethanolamine
22:5 18:1 20:0 20:3 20:4 22:4 20:2 20:1
Lyso-phosphatidylglycerol
18:1 18:0
1.0 0.9
Effect size
(FC for 1% increase in filamentation)
Phospholipids
Phospohatidylcholine
16:1/22:4 16:1/20:1 18:0/22:6 16:1/22:5 14:0/20:4 16:1/22:6 20:0/20:4 18:0/20:4 16:1/20:0 18:1/20:4 14:0/16:1 16:1/18:3 14:0/16:0 14:0/20:0 16:0/20:1 16:0/18:0 18:0/18:0 14:0/18:0
Plasmanylcholine
18:0/20:5 18:0/22:4 16:0/18:1 16:0/20:3 16:0/22:4 18:0/18:1 18:0/20:2 16:0/16:0 18:0/22:5 16:0/18:0 16:0/20:1 18:0/20:1 18:0/16:0 18:0/18:0 16:0/20:0 18:0/20:0
Plasmenylcholine
20:1/16:1 20:0/16:1 18:0/20:5 20:0/20:3 16:0/20:5 18:1/22:6 20:1/20:3 16:0/20:2 20:0/18:0 18:0/16:1 16:1/16:1 16:0/15:0 18:1/16:1 16:0/16:1 18:0/20:4 18:0/16:0 18:0/20:0
Phospohatidylserine
18:0/18:2 16:1/18:1 16:0/18:1 16:0/18:3 18:1/20:3 16:0/18:0 20:2/20:3 18:3/20:4 20:4/20:4 20:3/20:4 20:4/22:4 20:1/20:4 20:2/20:4 18:2/20:4
1.10 1.05 1.00 0.95 0.90
Effect size
(FC for 1% increase in filamentation)
Phospohatidylethanolamine
20:2/20:3 20:0/20:0 18:1/20:0 20:1/20:3 18:0/18:3 18:1/18:2 18:0/20:4 18:1/20:3 18:1/18:1 18:1/20:5 18:1/20:1 18:1/20:4
Plasmanylethanolamine
16:0/16:1 16:0/18:2 18:0/20:2 16:0/20:1 16:0/18:1 18:0/16:1 18:0/20:4 18:0/22:4 16:0/22:4
Plasmenylethanolamine
18:0/14:0 20:0/18:1 20:0/16:1 20:0/18:2 18:0/16:0 18:1/22:5 18:1/16:0 16:1/22:4 16:0/22:5 18:0/18:2 18:1/18:2 18:0/22:5 16:0/18:1 16:0/20:3 18:0/16:1 18:1/20:3 16:1/18:1 18:1/18:0 16:0/20:0 18:1/22:4 18:1/16:1 18:1/20:5 18:1/22:6 18:0/20:3 16:1/20:4 18:0/22:4 18:0/20:4 18:0/20:5 16:1/20:2 18:1/20:4 16:0/22:4 18:0/18:0 16:0/20:4 18:1/18:1 18:0/22:6 18:0/18:1 16:0/22:6 18:0/20:0 18:1/20:0 16:0/20:5 18:1/20:2 16:0/20:1 16:0/20:2 18:1/20:1 18:0/20:1 18:0/20:2
1.05 1.00 0.95
Effect size
(FC for 1% increase in filamentation)
Phospohatidylglycerol
16:0/18:1 18:1/18:1 18:1/18:2 18:0/18:2 16:0/18:2 18:0/20:3 14:0/18:1 18:0/22:5 18:0/20:4 16:1/18:1 16:1/18:2 16:0/20:3 16:0/16:1 18:0/18:1 18:0/22:6 14:0/18:2 18:0/20:2 18:0/18:0 18:1/20:2 16:1/16:1 18:1/18:3 18:1/20:3 16:0/20:2 16:0/22:5 18:1/22:5 16:0/20:4 18:0/20:1 16:1/18:0 18:1/22:6 16:0/20:1 18:1/20:1 18:2/18:2 16:0/22:6 14:0/16:1 16:1/20:3 16:1/20:2 18:1/20:0 18:2/20:2 16:1/18:3 16:0/18:3 18:2/20:3 18:1/22:4 18:3/20:4
1.05 1.00 0.95 0.90
Effect size
(FC for 1% increase in filamentation)
Filament-associated
Sphere-associated
NA

**Supplementary figure 7. Relating to Figure 3. Multivariate regression of virion lipid composition with shape in longitudinal samples**

Multivariate regression analysis relating individual lipid species abundance in virion envelopes to virion shape, with timepoint and virus strain as covariates. Lipid species previously identified as filament-associated or sphere-associated in Figures 2 and S3 are shown in orange and blue, respectively. Only significant associations after multiple-testing correction are shown. Effect sizes represent the estimated fold change in lipid class abundance per one-percentage-point increase in the proportion of filamentous particles. Lines indicate the 95% confidence intervals.
