## Supplementary material for "Specific lipid changes control virion shape during influenza A virus infection": Figure S8

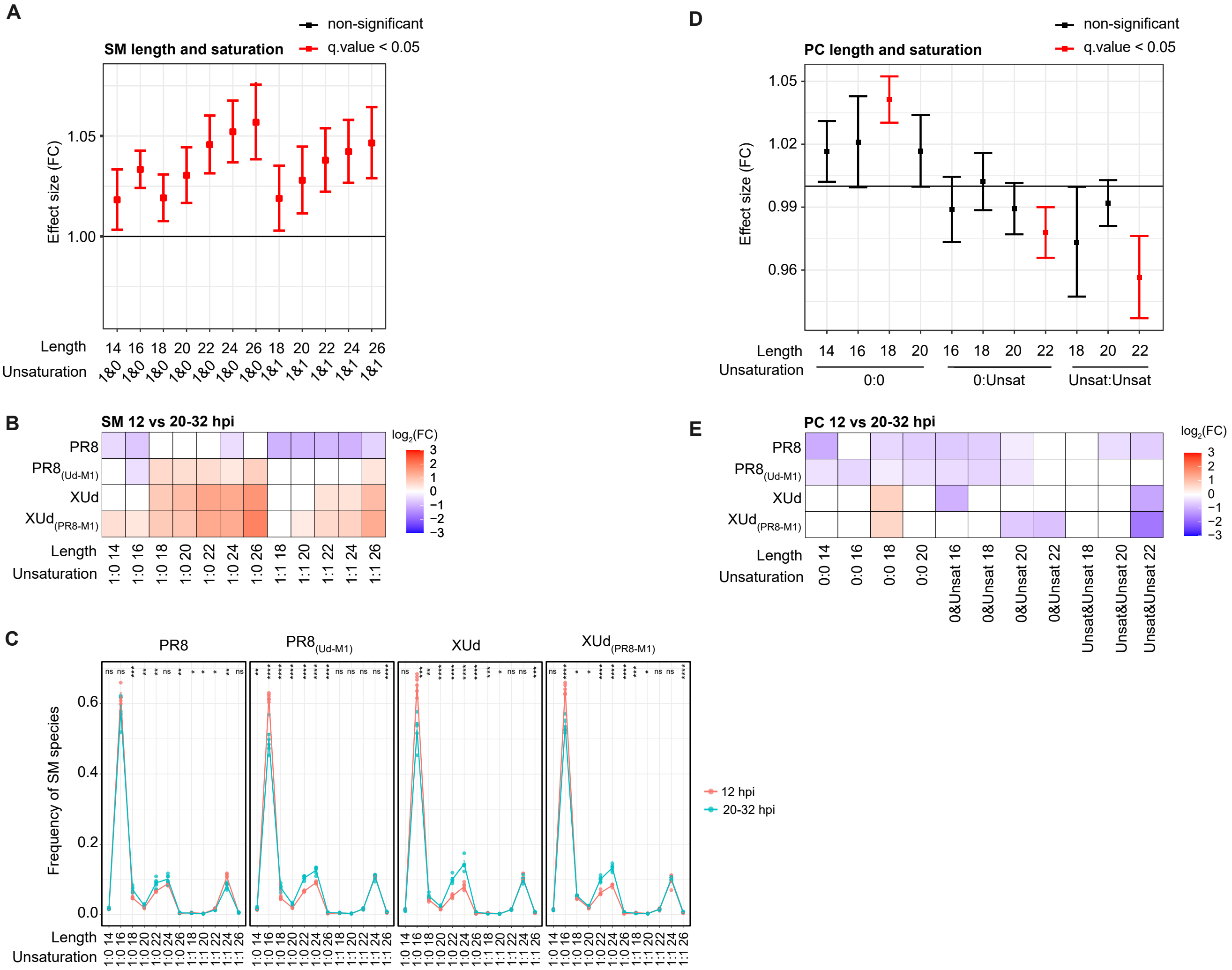


A
SM length and saturation
non-significant
q.value < 0.05
Effect size (FC)
1.05
1.00
Length 14 16 18 20 22 24 26 18 20 22 24 26
Unsaturation 1&0 1&0 1&0 1&0 1&0 1&0 1&0 1&1 1&1 1&1 1&1 1&1

B
SM 12 vs 20-32 hpi
PR8
$PR8_{(Ud-M1)}$
XUd
$XUd_{(PR8-M1)}$
Length
Unsaturation
1:0 14
1:0 16
1:0 18
1:0 20
1:0 22
1:0 24
1:0 26
1:1 18
1:1 20
1:1 22
1:1 24
1:1 26
$log_2(FC)$
3
2
1
0
−1
−2
−3

C
Frequency of SM species
0.6
0.4
0.2
0.0
PR8
ns ns *** ** ** ns ** * * * ** ns
$PR8_{(Ud-M1)}$
** **** **** **** **** **** **** ns ns ns ns ****
XUd
ns *** ** **** **** **** **** *** * ns ns ***
$XUd_{(PR8-M1)}$
ns **** * * **** **** **** *** * ns ns ****
Length
Unsaturation
1:0 14 1:0 16 1:0 18 1:0 20 1:0 22 1:0 24 1:0 26 1:1 18 1:1 20 1:1 22 1:1 24 1:1 26
1:0 14 1:0 16 1:0 18 1:0 20 1:0 22 1:0 24 1:0 26 1:1 18 1:1 20 1:1 22 1:1 24 1:1 26
1:0 14 1:0 16 1:0 18 1:0 20 1:0 22 1:0 24 1:0 26 1:1 18 1:1 20 1:1 22 1:1 24 1:1 26
1:0 14 1:0 16 1:0 18 1:0 20 1:0 22 1:0 24 1:0 26 1:1 18 1:1 20 1:1 22 1:1 24 1:1 26
12 hpi
20-32 hpi

D
PC length and saturation
non-significant
q.value < 0.05
Effect size (FC)
1.05
1.02
0.99
0.96
Length 14 16 18 20 16 18 20 22 18 20 22
Unsaturation 0:0 0:Unsat Unsat:Unsat

E
PC 12 vs 20-32 hpi
PR8
$PR8_{(Ud-M1)}$
XUd
$XUd_{(PR8-M1)}$
Length
Unsaturation
0:0 14
0:0 16
0:0 18
0:0 20
0&Unsat 16
0&Unsat 18
0&Unsat 20
0&Unsat 22
Unsat&Unsat 18
Unsat&Unsat 20
Unsat&Unsat 22
$log_2(FC)$
3
2
1
0
−1
−2
−3

**Supplementary figure 8. Relating to Figure 3. Relationships between phosphatidylcholine and sphingomyelin physicochemical properties and virion shape**

A) Multivariate linear regression analysis of the association between SM species abundance and virion shape. SM species are grouped according to acyl chain length.

B) Longitudinal changes in SM species abundance between virions produced by 12 hpi and those produced from 20–32 hpi.

C) Relative abundance of within class SM species in virions produced by 12 h and during 20-32 hpi.

D) Multivariate linear regression analysis of the association between PC species abundance and virion shape.

E) Longitudinal changes in PC species abundance between virions produced by 12 hpi and those produced from 20–32 hpi.

SM and PC species are grouped according to acyl chain length and degree of unsaturation. In **A** and **D**, multivariate linear regression models included virus strain and timepoint as covariates. Effect sizes represent the estimated fold change in lipid class abundance per one-percentage-point increase in the proportion of filamentous particles. Lines indicate the 95% confidence intervals.
