## Supplementary material for "Specific lipid changes control virion shape during influenza A virus infection": Figure S9

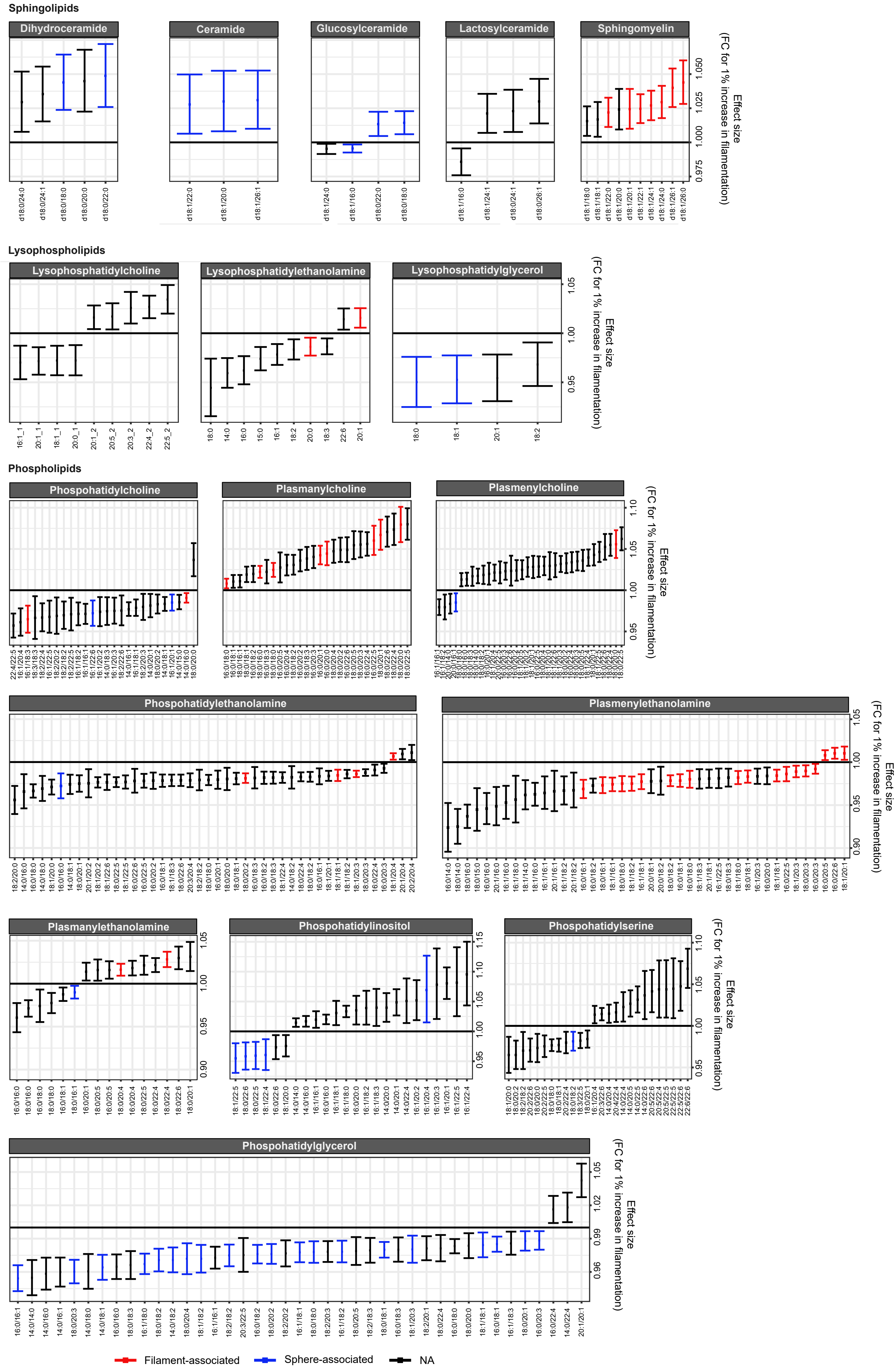

Sphingolipids
Dihydroceramide
d18:0/24:0 d18:0/24:1 d18:0/18:0 d18:0/20:0 d18:0/22:0
Ceramide
d18:1/22:0 d18:1/20:0 d18:1/26:1
Glucosylceramide
d18:1/24:0 d18:1/16:0 d18:0/22:0 d18:0/18:0
Lactosylceramide
d18:1/16:0 d18:1/24:1 d18:0/24:1 d18:0/26:1
Sphingomyelin
d18:1/18:0 d18:1/18:1 d18:1/22:0 d18:1/20:0 d18:1/20:1 d18:1/22:1 d18:1/24:1 d18:1/24:0 d18:1/26:1 d18:1/26:0
1.050 1.025 1.000 0.975
Effect size (FC for 1% increase in filamentation)
Lysophospholipids
Lysophosphatidylcholine
16:1_1 20:1_1 18:1_1 20:0_1 20:1_2 20:5_2 20:3_2 22:4_2 22:5_2
Lysophosphatidylethanolamine
18:0 14:0 16:0 15:0 16:1 18:2 20:0 18:3 22:6 20:1
Lysophosphatidylglycerol
18:0 18:1 20:1 18:2
1.05 1.00 0.95
Effect size (FC for 1% increase in filamentation)
Phospholipids
Phospohatidylcholine
22:4/22:5 16:1/20:4 16:1/18:3 18:3/18:3 18:2/22:4 16:1/22:5 18:2/20:2 18:2/18:2 18:2/22:5 16:1/18:2 16:1/16:1 16:1/22:6 16:1/20:2 14:0/18:3 16:1/20:3 18:2/22:6 14:0/16:1 16:1/18:1 18:2/20:3 14:0/20:1 18:0/20:2 14:0/18:1 16:1/20:1 14:0/15:0 14:0/16:0 18:0/20:0
Plasmanylcholine
16:0/18:0 16:0/18:1 18:0/16:1 18:0/18:1 16:0/18:2 18:0/16:0 16:0/18:3 18:0/18:0 16:0/20:5 16:0/20:4 18:0/18:2 16:0/20:2 18:0/18:3 16:0/20:3 16:0/20:1 16:0/20:0 18:0/20:4 18:0/20:2 16:0/22:6 18:0/20:5 18:0/20:3 16:0/22:4 16:0/22:5 18:0/20:1 18:0/22:6 18:0/22:4 18:0/20:0 18:0/22:5
Plasmenylcholine
16:1/16:1 16:1/18:2 20:0/14:0 20:0/16:1 18:0/18:0 18:0/16:0 18:0/18:3 18:0/14:0 18:0/18:2 16:0/20:1 18:1/20:4 20:0/22:5 16:0/20:3 16:0/22:6 16:0/20:2 18:1/20:5 18:1/20:2 18:1/20:1 16:0/22:5 18:0/20:4 18:1/20:0 18:1/22:6 18:1/20:3 18:0/20:2 16:0/22:4 18:0/20:3 18:0/20:5 18:1/22:4 18:0/20:1 18:1/22:5 18:0/22:6 18:0/22:4 18:0/20:0 18:0/22:5
1.10 1.05 1.00 0.95
Effect size (FC for 1% increase in filamentation)
Phospohatidylethanolamine
18:2/20:0 14:0/16:0 16:0/18:0 14:0/18:0 18:1/20:0 16:0/16:0 14:0/18:1 18:0/20:1 20:1/20:2 18:1/20:2 18:1/22:6 18:0/22:5 18:1/22:5 16:0/22:6 16:0/22:5 16:0/20:2 16:0/18:1 18:1/18:3 18:0/22:6 20:3/20:4 18:2/18:2 18:0/18:0 16:0/20:1 18:0/20:0 18:0/18:1 18:0/20:2 16:0/18:3 16:0/18:2 18:0/18:3 18:1/22:4 14:0/18:2 18:0/22:4 18:0/18:2 16:0/16:1 18:1/20:1 18:1/18:1 18:1/18:2 18:1/20:3 18:0/20:3 16:0/22:4 16:0/20:3 18:1/20:4 20:1/20:4 20:2/20:4
Plasmenylethanolamine
16:0/14:0 18:0/14:0 18:0/16:0 18:0/15:0 16:0/16:0 20:1/16:0 16:1/16:0 16:1/18:0 18:1/14:0 18:1/16:0 16:1/16:1 20:1/16:1 16:1/18:2 20:1/18:2 16:0/16:1 16:0/18:2 18:0/16:1 18:1/16:1 18:0/18:0 18:1/18:2 16:1/18:1 20:0/18:1 20:0/18:2 18:0/18:2 16:0/18:1 16:0/18:0 18:1/18:3 20:1/18:1 16:1/22:5 18:0/18:3 18:1/18:0 18:0/18:1 16:1/20:3 16:0/20:0 18:1/18:1 16:0/22:5 18:1/20:3 18:0/20:3 16:0/20:3 16:0/20:5 16:0/22:6 18:1/20:1
1.05 1.00 0.95 0.90
Effect size (FC for 1% increase in filamentation)
Plasmanylethanolamine
16:0/16:0 18:0/16:0 16:0/18:0 18:0/18:0 16:0/18:1 18:0/16:1 16:0/20:1 18:0/20:5 16:0/20:5 18:0/20:4 16:0/20:4 18:0/22:5 16:0/22:4 18:0/22:4 18:0/22:6 18:0/20:1
1.05 1.00 0.95 0.90
Phospohatidylinositol
18:1/22:5 18:0/22:6 18:0/22:5 18:1/22:4 16:0/22:6 18:1/20:0 14:0/14:0 14:0/16:0 16:1/16:1 16:0/16:0 16:1/18:1 16:1/18:0 16:0/20:0 16:1/18:2 16:1/18:3 14:0/20:0 14:0/20:1 14:0/22:4 16:1/20:2 16:1/20:4 16:1/20:3 16:1/20:1 16:1/22:5 16:1/22:4
1.15 1.10 1.05 1.00 0.95
Phospohatidylserine
18:1/20:0 18:0/20:2 18:2/18:2 20:2/22:6 18:0/20:0 20:2/22:5 18:0/18:0 18:0/18:1 20:2/22:4 18:0/18:2 18:3/22:5 18:0/20:1 16:1/20:4 20:3/22:6 14:0/20:4 20:4/22:4 14:0/22:4 14:0/20:5 14:0/22:5 14:0/22:6 20:5/22:6 20:5/22:4 20:5/22:5 22:5/22:5 22:5/22:6 22:6/22:6
1.10 1.05 1.00 0.95
Effect size (FC for 1% increase in filamentation)
Phospohatidylglycerol
16:0/16:1 14:0/14:0 14:0/16:0 14:0/16:1 18:0/20:3 14:0/18:0 14:0/18:1 16:0/16:0 18:0/18:3 16:1/18:0 18:0/18:2 14:0/18:2 18:0/20:4 18:1/18:2 16:1/16:1 18:2/18:2 20:3/22:5 16:0/18:2 18:0/20:2 18:2/20:2 16:1/18:1 18:0/18:0 18:2/20:3 16:1/18:2 18:0/20:5 18:2/18:3 18:0/18:1 16:0/18:3 18:1/20:3 18:2/20:1 18:0/22:4 16:0/18:0 18:0/20:0 18:1/18:1 16:0/18:1 16:1/18:3 18:0/20:1 16:0/20:3 16:0/22:4 14:0/22:4 20:1/20:1
1.05 1.02 0.99 0.96
Effect size (FC for 1% increase in filamentation)
Filament-associated
Sphere-associated
NA

**Supplementary figure 9. Relating to Figure 4. Multivariate regression of cellular lipid composition with shape of the progeny virion population in longitudinal samples**

Multivariate regression analysis relating individual lipid species abundance in cellular membranes to virion shape, with timepoint and virus strain as covariates. Lipid species previously identified as filament-associated or sphere-associated in Figures 2 and S3 are shown in orange and blue, respectively. Only significant associations after multiple-testing correction are shown. Effect sizes represent the estimated fold change in lipid class abundance per one-percentage-point increase in the proportion of filamentous particles. Lines indicate the 95% confidence intervals.
