## Supplementary material for "Specific lipid changes control virion shape during influenza A virus infection": Figure S10

**A**

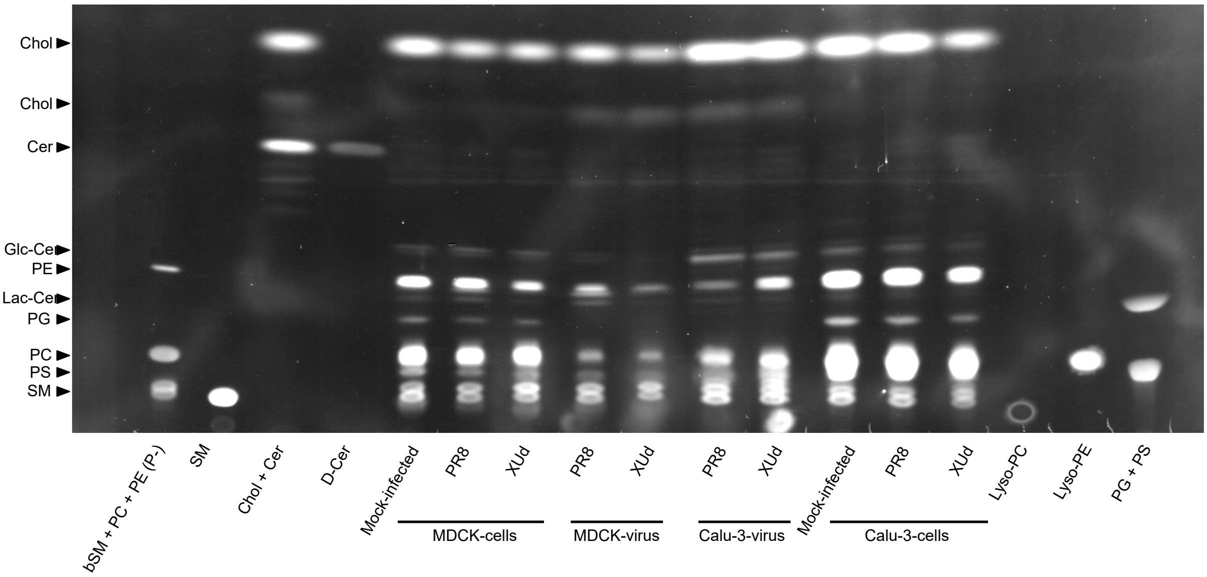

Chol
Chol
Cer
Glc-Cer
PE
Lac-Cer
PG
PC
PS
SM
bSM + PC + PE (P-)
SM
Chol + Cer
D-Cer
Mock-infected
PR8
XUd
MDCK-cells
PR8
XUd
MDCK-virus
PR8
XUd
Calu-3-virus
Mock-infected
PR8
XUd
Calu-3-cells
Lyso-PC
Lyso-PE
PG + PS


**B**

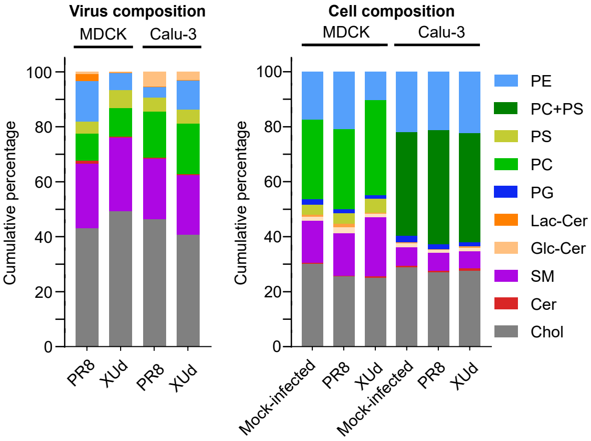

Virus composition
MDCK
Calu-3
Cumulative percentage
100
80
60
40
20
0
PR8
XUd
PR8
XUd
Cell composition
MDCK
Calu-3
Cumulative percentage
100
80
60
40
20
0
Mock-infected
PR8
XUd
Mock-infected
PR8
XUd
PE
PC+PS
PS
PC
PG
Lac-Cer
Glc-Cer
SM
Cer
Chol

**Supplementary figure 10. Relating to Figure 4. HPTLC**

A) HPTLC analysis of lipids extracted from cells and virions derived from PR8- and XUd-infected MDCK and Calu-3 cells. Lipid standards included ceramide (d18:1/18:0), dihydroceramide (d18:0/18:0), sphingomyelin (d18:1/18:0), brain-derived sphingomyelin, plasmalogen phosphatidylethanolamine (18:0/18:1), phosphatidylcholine (18:0/18:0), phosphatidylglycerol (18:0/18:0), phosphatidylserine (18:0/18:0), lysophosphatidylcholine (16:0), lysophosphatidylethanolamine (18:1), and cholesterol. Virion-HPTLC results from this plate are shown in Figure 5E.

B) Total signal-normalized quantification of lipid band intensities in virion samples (left; same data as in Fig. 5E) and cell samples (right).
