## Supplementary material for "Specific lipid changes control virion shape during influenza A virus infection": Figure S11

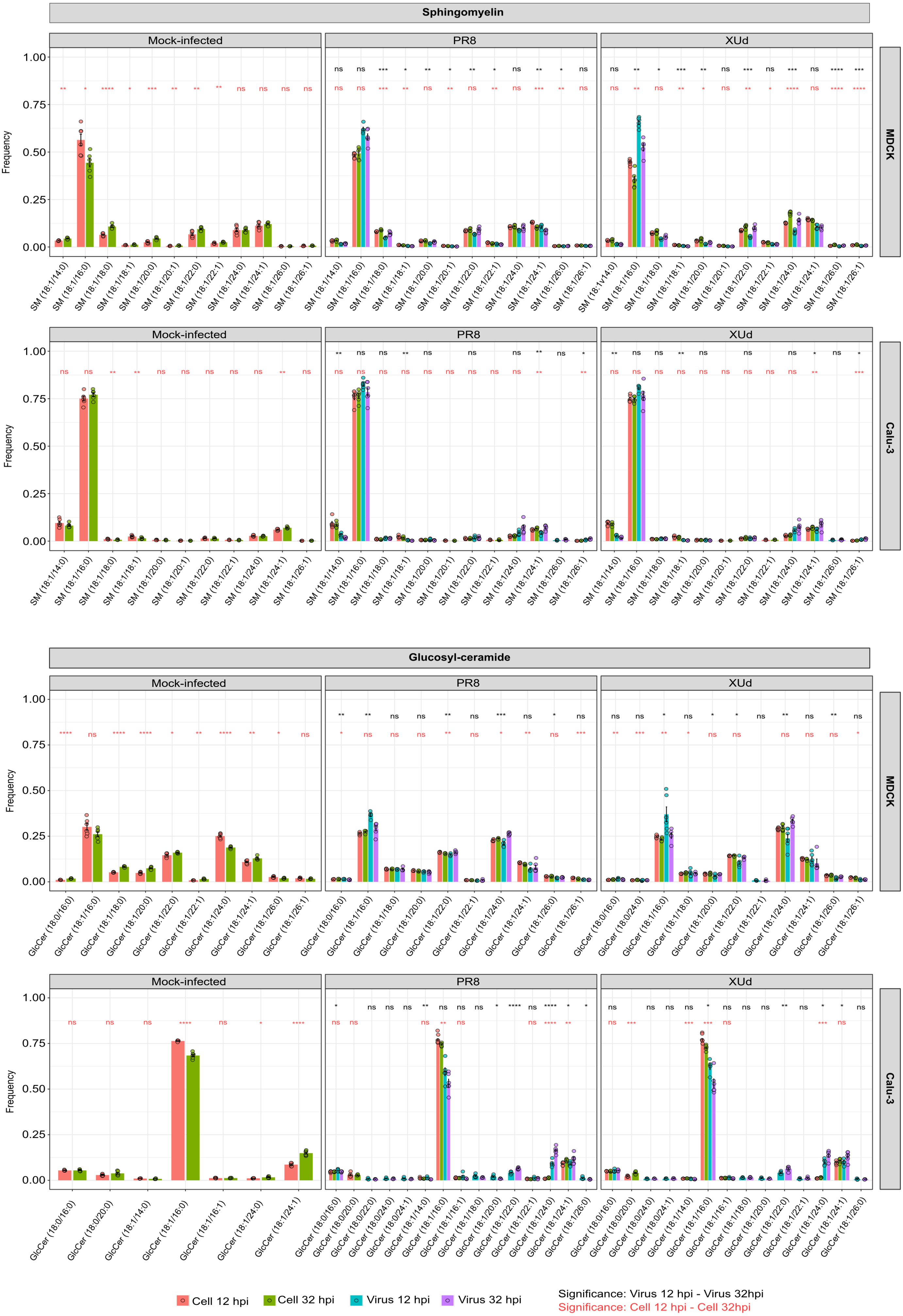

Sphingomyelin
MDCK
Frequency
1.00 0.75 0.50 0.25 0.00
Mock-infected
** * **** * *** ** ** ** ns ns ns ns
SM (18:1/14:0) SM (18:1/16:0) SM (18:1/18:0) SM (18:1/18:1) SM (18:1/20:0) SM (18:1/20:1) SM (18:1/22:0) SM (18:1/22:1) SM (18:1/24:0) SM (18:1/24:1) SM (18:1/26:0) SM (18:1/26:1)
PR8
ns ns *** * ** * ** * ns ** * ns
ns ns *** ** ns ** ns ** ns *** ** ns
SM (18:1/14:0) SM (18:1/16:0) SM (18:1/18:0) SM (18:1/18:1) SM (18:1/20:0) SM (18:1/20:1) SM (18:1/22:0) SM (18:1/22:1) SM (18:1/24:0) SM (18:1/24:1) SM (18:1/26:0) SM (18:1/26:1)
XUd
ns ** * *** ** ns *** ns *** ns **** ***
ns ** ns ** * ns ** * **** ns **** ****
SM (18:1v14:0) SM (18:1/16:0) SM (18:1/18:0) SM (18:1/18:1) SM (18:1/20:0) SM (18:1/20:1) SM (18:1/22:0) SM (18:1/22:1) SM (18:1/24:0) SM (18:1/24:1) SM (18:1/26:0) SM (18:1/26:1)
Calu-3
Frequency
1.00 0.75 0.50 0.25 0.00
Mock-infected
ns ns ** ** ns ns ns ns ns ** ns
SM (18:1/14:0) SM (18:1/16:0) SM (18:1/18:0) SM (18:1/18:1) SM (18:1/20:0) SM (18:1/20:1) SM (18:1/22:0) SM (18:1/22:1) SM (18:1/24:0) SM (18:1/24:1) SM (18:1/26:1)
PR8
** ns ns ** ns ns ns ** ns *
ns ns ns ns ns ns ns ns ns ** **
SM (18:1/14:0) SM (18:1/16:0) SM (18:1/18:0) SM (18:1/18:1) SM (18:1/20:0) SM (18:1/20:1) SM (18:1/22:0) SM (18:1/22:1) SM (18:1/24:0) SM (18:1/24:1) SM (18:1/26:0) SM (18:1/26:1)
XUd
** ns ns ** ns ns ns * ns *
ns ns ns ns ns ns ns ns ns ** ***
SM (18:1/14:0) SM (18:1/16:0) SM (18:1/18:0) SM (18:1/18:1) SM (18:1/20:0) SM (18:1/20:1) SM (18:1/22:0) SM (18:1/22:1) SM (18:1/24:0) SM (18:1/24:1) SM (18:1/26:0) SM (18:1/26:1)
Glucosyl-ceramide
MDCK
Frequency
1.00 0.75 0.50 0.25 0.00
Mock-infected
**** ns **** **** * ** **** ** * ns
GlcCer (18:0/16:0) GlcCer (18:1/16:0) GlcCer (18:1/18:0) GlcCer (18:1/20:0) GlcCer (18:1/22:0) GlcCer (18:1/22:1) GlcCer (18:1/24:0) GlcCer (18:1/24:1) GlcCer (18:1/26:0) GlcCer (18:1/26:1)
PR8
** ** ns ns ** ns *** ns * ns
* ns ns ns ** ns * ** ns ***
GlcCer (18:0/16:0) GlcCer (18:1/16:0) GlcCer (18:1/18:0) GlcCer (18:1/20:0) GlcCer (18:1/22:0) GlcCer (18:1/22:1) GlcCer (18:1/24:0) GlcCer (18:1/24:1) GlcCer (18:1/26:0) GlcCer (18:1/26:1)
XUd
ns ns * ns * * ns ** ns ** ns
** *** ** * ns ns ns ns ns *
GlcCer (18:0/16:0) GlcCer (18:0/24:0) GlcCer (18:1/16:0) GlcCer (18:1/18:0) GlcCer (18:1/20:0) GlcCer (18:1/22:0) GlcCer (18:1/22:1) GlcCer (18:1/24:0) GlcCer (18:1/24:1) GlcCer (18:1/26:0) GlcCer (18:1/26:1)
Calu-3
Frequency
1.00 0.75 0.50 0.25 0.00
Mock-infected
ns ns ns **** ns * ****
GlcCer (18:0/16:0) GlcCer (18:0/20:0) GlcCer (18:1/14:0) GlcCer (18:1/16:0) GlcCer (18:1/16:1) GlcCer (18:1/24:0) GlcCer (18:1/24:1)
PR8
* ns ns ns ** ns ns ns * **** ns **** * *
ns ns ns ** ns ns **** **
GlcCer (18:0/16:0) GlcCer (18:0/20:0) GlcCer (18:0/22:0) GlcCer (18:0/24:0) GlcCer (18:0/24:1) GlcCer (18:1/14:0) GlcCer (18:1/16:0) GlcCer (18:1/16:1) GlcCer (18:1/18:0) GlcCer (18:1/20:0) GlcCer (18:1/22:0) GlcCer (18:1/22:1) GlcCer (18:1/24:0) GlcCer (18:1/24:1) GlcCer (18:1/26:0)
XUd
ns ns ns ns * ns ns ns ** ns * * ns
ns *** *** *** ns *** ns
GlcCer (18:0/16:0) GlcCer (18:0/20:0) GlcCer (18:0/24:0) GlcCer (18:0/24:1) GlcCer (18:1/14:0) GlcCer (18:1/16:0) GlcCer (18:1/16:1) GlcCer (18:1/18:0) GlcCer (18:1/20:0) GlcCer (18:1/22:0) GlcCer (18:1/22:1) GlcCer (18:1/24:0) GlcCer (18:1/24:1) GlcCer (18:1/26:0)
Cell 12 hpi
Cell 32 hpi
Virus 12 hpi
Virus 32 hpi
Significance: Virus 12 hpi - Virus 32hpi
Significance: Cell 12 hpi - Cell 32hpi

**Supplementary figure 11. Relating to Figure 5. Different relative abundance of lipid species in virions and cells.**

Relative abundance of individual SM, and Glc-Cer species in cells and virions from MDCK-derived samples produced by 12 hpi and from 20–32 hpi, and from Calu-3-derived samples produced by 12 and from 12-32 hpi. Statistical significance was assessed using two-sided Welch’s *t*-tests comparing lipid abundances separately in virions and cells. Significance annotations are shown in black and red for virion and cell comparisons, respectively. Error bars indicate the standard error of the mean. *, $P < 0.05$; **, $P < 0.01$; ***, $P < 0.001$; ****, $P < 0.0001$; ns, non significant.
