## Supplementary material for "Specific lipid changes control virion shape during influenza A virus infection": Figure S12

**A**

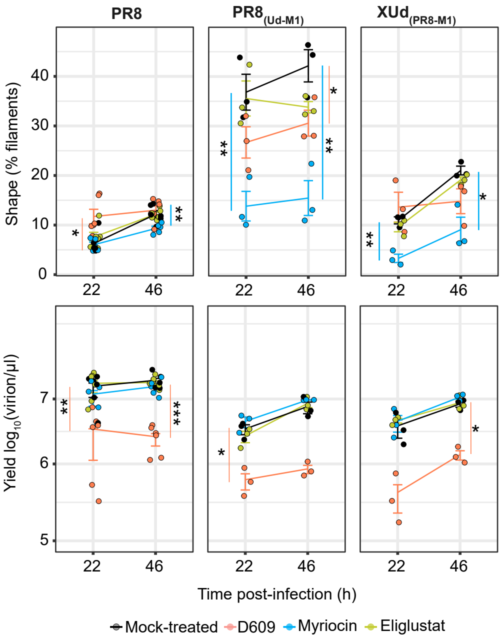

PR8
$PR8_{(Ud-M1)}$
$XUd_{(PR8-M1)}$
Shape (% filaments)
0
10
20
30
40
*
**
**
*
**
**
*
22
46
22
46
22
46
Yield $\log_{10}$(virion/µl)
5
6
7
**
***
*
*
22
46
22
46
22
46
Time post-infection (h)
Mock-treated
D609
Myriocin
Eliglustat


**B**

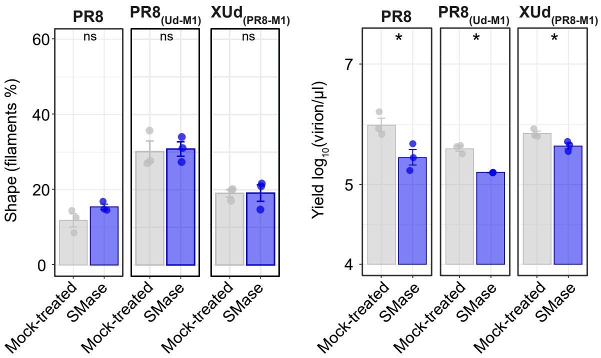

PR8
$PR8_{(Ud-M1)}$
$XUd_{(PR8-M1)}$
Shape (filaments %)
0
20
40
60
ns
ns
ns
Mock-treated
SMase
Mock-treated
SMase
Mock-treated
SMase
PR8
$PR8_{(Ud-M1)}$
$XUd_{(PR8-M1)}$
Yield $\log_{10}$(virion/µl)
4
5
7
*
*
*
Mock-treated
SMase
Mock-treated
SMase
Mock-treated
SMase

**Supplementary figure 12. Relating to Figure 6. Altering the cellular lipid environment changes virion shape**

A) Percentage of filamentous virions and viral yield from high-MOI PR8-, $XUd_{(PR8-M1)}$-, and $PR8_{(Ud-M1)}$-infected MDCK cells treated with D609 (orange), myriocin (blue), or eliglustat (green), compared with untreated controls (black). For PR8, $n = 6$ for D609, eliglustat, and mock-treated controls, and $n = 5$ for myriocin. For $XUd_{(PR8-M1)}$ and $PR8_{(Ud-M1)}$, $n = 3$ for all treatment and control conditions. Media was replaced and drug added at 4 and 22 hpi; supernatants were collected at 22 and 46 hpi.

B) Percentage of filamentous virions and viral yield from high-MOI PR8-, $XUd_{(PR8-M1)}$-, and $PR8_{(Ud-M1)}$-infected MDCK cells with recombinant SMase. Infected MDCK cells treated with neutral sphingomyelinase (SMase) from 22 to 23 hpi, followed by washing and medium replacement. Supernatants were collected from 23 to 24 hpi and analyzed by flow virometry. $n = 3$ independent experiments.

Treatments were compared with time-matched mock-treated controls using two-sided Welch’s t-tests. Error bars indicate the standard error of the mean. *, $P < 0.05$; **, $P < 0.01$; ***, $P < 0.001$; ****, $P < 0.0001$; ns, not significant.
